# Micromilled microwells in standard cell culture plates coupled to a thermoplastic microfluidic chip for high-content screening and flow cytometry of colorectal cancer spheroids

**DOI:** 10.64898/2026.12.18.775092

**Authors:** Anna Schreiber, Léa Blanc, Barnabé Thérond, Baptiste Gabin, Fatima Abylgazina, Fabrice Licata, Jean-Christophe Galas, Nathalie Mignet, Jean-Marc Di Meglio, Johanne Seguin, Hugo Salmon

**Author notes:** Contributed equally to this work (Johanne Seguin, Hugo Salmon).

## Abstract

Colorectal cancer is the second leading cause of cancer death worldwide, yet accessible and accurate tumour models for therapeutic screening remain limited. Three-dimensional models such as tumour spheroids offer physiologically relevant in vitro systems to study tumour behaviour and drug responses. Microfluidic combined to microwells technology provides precise control over spheroid formation and long-term culture, but the cost and complexity of device fabrication limit their widespread adoption in oncology research.

Here, we micromilled arrays of microwells into a standard cell culture plate and bonded them to a thermoplastic microfluidic chip via a pressure-sensitive adhesive, enabling rapid, reproducible, cleanroom-free prototyping. The fully transparent composite device minimizes optical interfaces, is compatible with confocal and light sheet microscopy, and allows reversible bonding for sample retrieval and device reuse. It supports the formation of a homogeneous population of 600 colorectal cancer spheroids (∼150 µm) from human HCT116 or mouse CT-26 cells. We confirmed spheroid viability for at least 7 days by ex situ flow cytometry and assessed 3D architecture and junction markers using ex situ light sheet and in situ confocal microscopy. This platform enables high-content analysis and spheroid recovery for downstream assays, making it a valuable tool for drug screening studies.

**Graphical Abstract:** 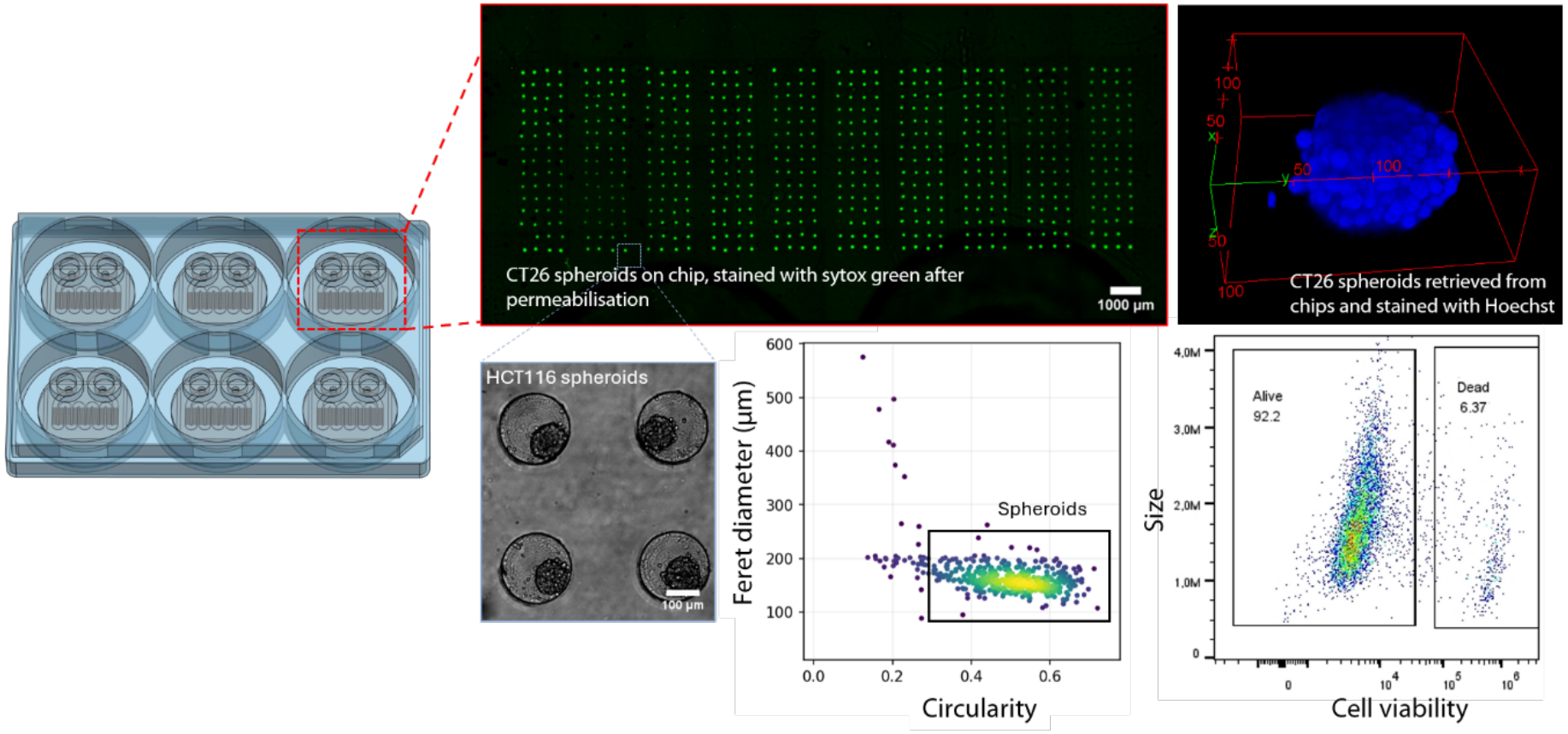

## Introduction

Colorectal cancer (CRC) was the second leading cause of cancer-related death worldwide in 2022^[1]^, and remains a significant therapeutic challenge, even for emerging immunotherapies^[2]^. In most cases, cancer-related mortality is associated with metastatic progression. Although systemic or locoregional chemotherapy and targeted biotherapies are available, they are only partially effective due to non-selective toxicity and the development of treatment resistance ^[3,4]^. Phase II clinical trial failures are primarily attributed to a lack of efficacy (50%), strategic issues (30%), and safety concerns (approximately 20%)^[5]^. The failure of novel drugs and nanoparticles in preclinical animal models has shown the need for physiologically relevant in vitro models^[6]^. Over the past decade, tumour modelling has progressed from simple 2D monocultures to sophisticated 3D systems that more faithfully recapitulate the in vivo microenvironment, including cell–cell interactions, tumour architecture, and nutrient and oxygen gradients^[6]^. In CRC specifically, 3D models exhibit significant differences in terms of proliferation, oncogene expression, and drug cytotoxicity and immune checkpoint protein expression such as PD-L1 compared to 2D culture^[7–9]^. However, despite their biological relevance, the use of 3D models like spheroid remains challenging due to expensive device (50 times the price of a conventional well plate), difficulties in maintaining long-term cultures, reproducibility issues, and complex culture conditions.

There is currently a wide range of commercial options available for the mass production of spheroids, with three major players offering excellent solutions. *StemCell Technologies* supports the production of 4,700 3D objects with AggreWell™, *4D Cell* enables the formation up to 91 spheroids in the SmartSphero, and *InSphero* offers both a well-based 384-spheroid Akura™ plate and a 7-spheroid microfluidic system. While these platforms provide convenient, standardised approaches to spheroid production, their cost limits their routine. Several laboratories have therefore developed microfluidic devices for 3D cell culture as a flexible alternative^[10]^, enabling precise control of physicochemical environment and facilitating the study of tumour cell behaviour and responses to stimuli while minimising reagent consumption^[11]^. Their integration with high-content screening (HCS) enables the rapid analysis of multiple cellular parameters, enhancing the ability to screen potential therapeutic compounds and identify novel drug candidates for CRC^[12,13]^ therapy. *Saint-Sardos et al.*^[14]^ achieved high-throughput droplet trapping in microfluidic chips, offering advantages for imaging and paving the way to the creation of the company *Okomera.* The device developed by *Wu et al*^[15]^ relies on the hanging-drop method to generate multiple replicates of controlled size. Others are closer to well plate, based on microwells, for example *Patra et al*. ^[16]^ proposed a polydimethylsiloxane (PDMS) device that ensures controlled spheroid size, multiple replicates and direct observation. This hybrid approach continues to gather interest, for example, to understand the importance of size in nanoparticle penetration in spheroids^[17]^. However, all this existing academic solutions carry their own drawbacks: droplet-trapping chips pose challenges for medium exchange, seeding variability and optical distortion^[14]^; hanging-drop systems are prone to evaporation, geometric instability, and optical distortion^[15]^; and PDMS-based devices suffer from drug absorption and complex handling requirements, as well as limitations for optical microscopy (thick substrate and multiple optical interfaces)^[16]^.

Here, we introduce a new thermoplastic chip that combines the advantages of thermoplastics (including biocompatility, optical transparency and reversible bonding) with easily embedded microwells for massive screening of sedimented spheroids. We fabricate a composite thermoplastic chip composed of (i) a styrenic block copolymer (SBC) which can easily prototyped and exhibits pressure sensitive adhesion properties ^[18,19]^; (ii) a 6-well culture plate, which is micromilled quickly in a straightforward manner. The hydrostatic pressure of the circuit is tuned via the reservoirs, and we can achieve gravity-driven sedimentation of cells. We can form a uniform population of 600 spheroids per chip and monitor it with live imaging. We characterise the chip’s flow dynamics via microscopy and provide both analytical and experimental modelling, establishing filling and medium-renewal performance. We test the platform’s capacity to support viable spheroid formation using HCT116 (human) and CT26 (murine) colorectal cancer cell lines. We finally validate their quality through viability assays using flow cytometry as well as their morphology, size and cell junctions by high-content imaging (HCI).

## Experimental

### 1. Device fabrication Micromilling

Culture chambers for spheroid formation were directly micromilled in 6-well plates (FALCON, 353046) using a Mini-mill 2 (Minitech Machinery Corp) machine equipped with 200 µm diameter miniature mills from NS Tool (RSE230, 0.2x0.6). The design, written in RStudio and converted to G-code, consisted of 10 arrays of 60 microwells (4 × 15) and an alignment landmark. The machine was controlled using Mach3 CNC Controller software (Minitech Machinery Corp).

#### Hot embossing

The chips and reservoirs were fabricated from *Flexdym*, a thermoplastic elastomer (Flow Matter), using a Sublym100 (Flow Matter SAS) hot embossing machine at 160°C for 180 seconds, followed by cooling. A brass mould containing four chip patterns was designed in Autodesk Fusion 360 and micromilled by a Mini-mill 3. The channel, 200 μm in height, consisted of ten rectangles measuring 6 mm × 1.6 mm connected by semicircles, with an inlet and outlet of 2 mm diameter. The chips were individually cut using a 28 mm punch for circular shapes and a 2 mm punch for the inlets and outlets. The reservoir layer, 3.5 mm thick, was produced using a 50-second cycle at 160°C and punched with holes of 10 mm (outer) and 6 mm (inner) diameter.

#### Assembly

Under a hood the 6 well plate, chips and reservoirs are cleaned using ethanol and milliQ water baths and dry with compressed air. Adhesive tape is used to remove the remaining dust. A first plasma treatment of 10 minutes was performed to increase hydrophilicity, after which the chips were aligned on the plate. Air plasma creates hydroxyl groups at the surface and makes it hydrophilic. We use it to bond the layers. Contact angle measurements confirmed the hydrophilization effect, with a 30° reduction in receding contact angle after 10 minutes for SBCs^[18]^ and a two-fold reduction in water contact angle after just 2 minutes for PS plates^[20]^, from 40 to 20. A second 10-minute air and 30W RF power plasma treatment was conducted with the reservoirs and the pre-assembled plate and chips, and all layers were then assembled. Baking at 80°C for 1 hour was performed to ensure bonding between all layers.

### 2. Cell culture

HCT116 human colon cancer cell line (ATCC, CCL-247) and CT-26 mouse colon cancer cell line (ATCC, CRL-2638) were used. Cells were cultured in Dulbecco’s Modified Eagle Medium (Gibco, 31966-021) supplemented with 10% (v/v) foetal bovine serum (Dominique Dutscher S1300-100) and 1% (v/v) penicillin-streptomycin (Gibco,15140-122). The cells were maintained in T75 cell culture flasks in a humidified incubator at 37°C with 5% CO2. They were passaged every three to four days by dissociation with 0.05% trypsin-EDTA (Gibco, 2300-054). For experiments, cells were dissociated, resuspended in DMEM, and counted using trypan blue exclusion in a cell counting chamber.

### 3. Device preparation and cell seeding Surface treatment

The chips and microwells surface were hydrophilized by plasma treatment (10 minutes). Following treatment, 100 µL of 70% ethanol was injected into one reservoir of each chip. Proper filling and absence of leaks were verified using an epifluorescence Axio zoom V16 macroscope (Zeiss). Residual air bubbles were eliminated by successive ethanol additions and gentle compression of the chip with tweezers. The chips were then sterilized in a UV sterilizer (WPI Cleanray-1000) for 10 minutes with the plate ‘s lid open, without prior ethanol removal. Under a laminar flow hood, ethanol was removed and the chips were rinsed 3 times with 100 µL of sterile PBS. An anti-adherence surface treatment was applied by injecting 100 µL of a 1% (w/v) Synperonic F108 solution in sterile PBS. This solution was prepared by dissolving 500 mg of Synperonic F108 (07579, Fluka, SIGMA- ALDRICH, Co., St Louis, MO) in 50 mL of sterile PBS, at room temperature then filtered (0.2 µm). After injection and homogenization of the treatment solution, the plates were hydrated with 2-3 mL of sterile PBS in the interstices of the plate, sealed with Parafilm, and incubated overnight at 37°C, 5% CO_2_.

#### Cell seeding - «back & forth»Process

The device was rinsed with sterile PBS followed by culture medium. A cell suspension with a density of 4 × 10^^^6 cells/mL was prepared, and 100 μL of this suspension was introduced into the inlet reservoir of the device. To ensure uniform distribution, an additional 30 μL of medium was added to the same reservoir and 50 μL was removed from the outlet. This process is repeated twice then inlet and outlet were inverted, and the same steps were followed. This process is called «back & forth» and is used for all the filling part of the experiments on chip. The chip was rinsed with culture medium to remove any cells that did not sediment before being incubated medium renewed every 48 hours.

### 4. Hydrodynamic model and characterization

Flow measurements were performed using an Axio Zoom v16 macroscope (Carl Zeiss France S.A.S.). Ethanol at 70% was injected to mimic the initial filling, and injection was recorded using Micromanager in phase contrast mode. Medium renewal was monitored by injecting a FITC (0.2mM) solution in PBS and recording in fluorescent mode to track fluid flow. Images were analysed using ImageJ and flow velocities were extracted from the images.

### 5. High content imaging and analysis

Images were acquired using an Axio Observer 7 epifluorescence microscope (10X, Carl Zeiss France SAS), yielding a dataset of 600 images from a single chip. The microscope scanned the chip sequentially from left to right and top to bottom across ten rectangles of 4×15 microwells each, following a serpentine path. The segmentation workflow operates exclusively on fluorescent images. We multiply an Otsu threshold method by an optimized correction factor α before being applied to produce the cell outline. Formally, we denote W(I, α) the outline obtained on image I with the correction parameter α. Segmentation was evaluate using the Dice score as a similarity metric, defined as 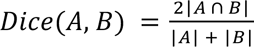 which measures the overlap between two binary masks^[21]^. The optimal α is determined by minimising the root mean square error over a labelled subset: J (*α*) = √[(1⁄*N*) Σᵢ (1 − *Dice*(*L*ᵢ, *W*(*I*ᵢ, *α*)))²], where Lᵢ denotes the ground-truth label for image I. Ground-truth masks were drawn manually in ImageJ on 100 images. These images were randomly selected across the whole chip, so that the reference set was not biased toward a particular region of the serpentine.

### 6. Viability assesses flow cytometry

Spheroids were cultured for 2, 5 or 6 days, with medium renewed every 48h and maintain in incubator at 37°C and 5% CO_2_. They were retrieved from the chips by adding 1 mL of trypsin-EDTA and incubating for 5 minutes at 37°C for cell dissociation. The microwells were gently rinsed with the trypsin solution using slow pipetting. Trypsin was neutralized by adding 1 mL of complete medium using a 1 mL pipette tip with slow, gentle pipetting. The contents of each well were collected and transferred to dedicated 2 mL Eppendorf tubes. Samples were centrifuged for 1 minute at 2000 rpm. Cell pellets were transferred to V-bottom 96-well plates (Costar, E09070J0) for staining and washed twice with 200 µL of PBS (1 minute at 4000 rpm). Cells were incubated with 30 µL of Via dyeRed 1:2000 (Cytek, SKU-R7-60008) for 30 minutes at 4°C, then washed twice with 200 µL of PBS (1 minute at 4000 rpm). 30 µL of permeabilization solution from the (BD Bioscience, 554714) was added, and cells were incubated for 30 minutes at 4°C. Cells were washed twice with 200 µL of PermWash buffer (BD Biosciences, 554714). Finally, cells were washed once with 200 µL of PBS (1 minute at 4000 rpm) and resuspend in FACS buffer (5% FBS, 2mM EDTA).

### 7. Immunofluorescent staining of cell junctions

After medium removal spheroid were rinsed with PBS, fixed with PFA 1% (Sigma Aldrich F8775) for 20 minutes and permeabilized with triton 0.5% (Sigma Aldrich T9284) for permeabilization, incubate 20 mn. After rinsing, and blocking for 30 minutes, they were incubated with primary antibodies Beta catenin (BioLegend, 631851) at 4°C overnight in the dark. After rinsing spheroids were incubated 1 hour with the secondary antibody (BioLegend, 408207) before imaging. To ensure the specificity, immunostaining was quantified and compared across between cells incubated with the secondary antibody alone, and cells incubated with both the primary and secondary antibodies after 9 days of culture. To compare experiments, β-catenin intensity was normalized to spheroid area and expressed as a fold change over the median of the secondary-only control of the same experiment.

### 8. Mounting procedure for light sheet microscopy

Spheroids were retrieved from the chips by gently adding 1 mL of PBS onto each chip, which was then carefully detached and placed in a bleach solution for decontamination. PBS containing the spheroids was collected into a 1.5 mL Eppendorf tube coated with PBS 5% FBS. Samples were centrifuged (100 g, 30 s, 4°C) and the supernatant was removed. From this step, spheroids were rinsed between each step with cold PBS with 5% FBS, pelleted by centrifugation (100 g, 30 s, 4°C) before each aspiration and reagents added gently to the side of the tube. Spheroids were fixed with cold 4 % PFA for 15 min at and permeabilized in cold 0.1 % Triton X-100 in PBS for 20 min. non-specific binding was blocked with blocking buffer (5% FBS in PBS) for 1 h at room temperature. All the antibodies were prepared in the blocking buffer solution. After which primary antibody anti-β-catenin (BioLegend, 631851, 2.5 µg/mL), was added and incubated overnight at 4°C, protected from light. Samples were then washed three times for 10 min in blocking buffer, and secondary antibody Alexa Fluor® 594 anti-rat IgG2b (BioLegend, 408207, 2.5 µg/mL) with Hoechst 33342 nuclear stain, were added and incubated for 2 h at room temperature, protected from light. Samples were washed three more times for 10 min in PBS + 5 % FBS before embedding in a 2 % low-melting-point agarose (Promega27806702) hydrogel dispensed into Lab-Tek slides (8 chambers) and allowed to gel at 4°C, after which blocks were carefully removed and immersed for 24 hours in CUBIC-R+(M) (TCI Chemicals, T3741) for RI matching. Cleared samples were imaged using an AxL Cleared Tissue LightSheet (AxL CTLS, Intelligent Imaging Innovations, 3i). Illumination was performed with 3i custom-designed objectives (0.14 NA). Detection used a PlanNeoFluar Z 1.0 x/0.25 NA objective (11 x total magnification) Samples were immersed in oil (Sigma-Aldrich, ref. 1046990500, refractive index 1.515-1.517).

### 9. Volume measurements using z stacks

Light sheet and confocal stacks were analysed in Fiji using MorphoLibJ^[22]^. Images were down sampled, smoothed with a Gaussian filter and thresholder using Otsu’s method. Holes were then filled and debris removed. Volumes were measured with Analyse Regions 3D, and segmentation was visually checked on the slices and on orthogonal views.

### 10. Artificial intelligence use

The data curation pipelines were developed with the assistance of Claude Sonnet 5.5 (Anthropic). Grammar and language of the manuscript were checked using Mistral Large 4 (Mistral AI). All AI-generated code and suggestions were reviewed, tested, and validated by the authors, who take full responsibility for the content of this work.

## Results

### 1. Design of the chip and microfabrication process

Our device combines a thermoplastic serpentine channel with a high-density microwell array milled directly into the bottom of a standard 6-well polystyrene (PS) culture plate, yielding six independent devices per plate. Each device comprises 600 microwells organised into 10 parallel arrays of 60 microwells (4×15 configurations) (**Fig. 1A**). A 200-µm-high channel covers the microwells. Microwells measure 200 µm in diameter and depth with 300 µm centre-to-centre spacing, allowing high-density culture and imaging of individual spheroid, while keeping spheroids small enough to limit diffusion gradients²³. The serpentine chip and reservoirs are produced by hot embossing on a reusable brass mould (**Fig. 1B**), yielding channels with 180 ± 2 µm deep, and the microwells are machined by CNC micro-milling in the PS 6-well plate (see Experimental, **Fig. SI.1**). Our chip is integrated into the culture plate itself, with 3.5-mm-high reservoirs that fit within the plate wells (**Fig. 1A**). This fabrication approach does not require cleanroom access, unlike PDMS devices typically made by SU-8 soft lithography and allows high reproducibility across microwells. Optical profilometry confirmed dimensional accuracy (**Fig. 1C**) and surface quality with flat bottoms (**Fig. SI.2**). A reproducible variation in depth is observed across the 600 microwells, due either to the visual adjustment of the zero point on the z-axis or to variations in depth within a single well. The chip operates by standard pipetting, without external pumps, tubing, or an oil phase, based on passive pumping via communicating vessels. Medium renewal is straightforward: the 32 µL working volume contained in the channel is easily exchanged through a 200 µL medium reservoir (100 µL × 2), which supports sustained culture without rapid nutrient depletion. Our channel is made of Flexdym, a transparent kstyrenic block copolymer (SBC) that, unlike PDMS, limits the absorption of small hydrophobic molecules. Although Flexdym is less gas-permeable than PDMS, oxygenation is ensured by the open reservoirs, which maintain a direct air-medium interface, and by diffusion through the thin medium layer^[23]^. Imaging is performed through the thin plate bottom (< 800 µm), which shortens the working distance and limits the optical path to three interfaces, enabling straightforward imaging on standard automated microscopes.

**Fig. 1:**
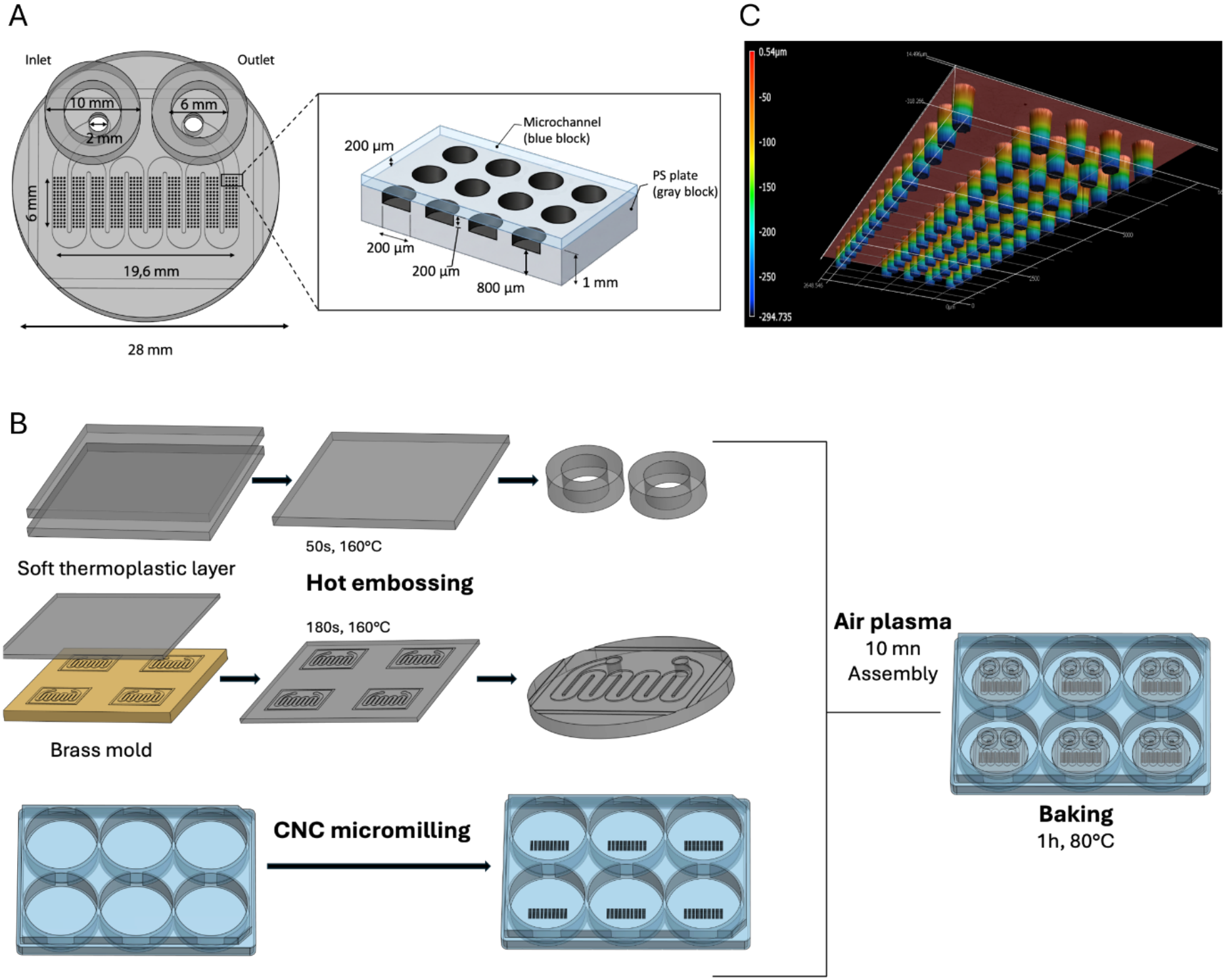
Design of the chip and microfabrication process based on a soft thermoplastic elastomer: (A) Chip layout: a 28 mm disc containing serpentine channels with an inlet and an outlet reservoir, whose floor is patterned with a dense array of 600 microwells, each 0.2 mm in diameter and depth; (B) Optical profilometry of the microwell layer shows uniform well depth across the array necessary for reproducible experiments; (C) Fabrication workflow for the three layers: hot embossing (80 s, 160 °C) of the soft thermoplastic layers on a brass mold, and CNC micromilling of the 6-well plat,, followed by plasma treatment (10 min) and baking (1 h, 80 °C) to assemble the final device. Subsequent surface treatment steps are not shown.

### 2. Characterization of fluid flow within the chip

#### 2.1. Analytical modeling of fluid flow

For the analytical model, the serpentine microfluidic channel is approximated as 10 straight rectangular channels (length l = 6 mm, width w = 1.6 mm, height h = 0.2 mm) connected in series by 9 half-annular turn of the same cross-section. Adjacent straight channels are separated by a 0.4 mm wall, so that each bend has an inner radius of 0.2 mm, an outer radius of 1.8 mm and an axe radius of 1.0 mm (*R_axe_* = *π* × 1.0 ≈ 3.1*mm*. The total developed length of the channel is therefore *L_tot_* ≈ 10 × 6 + 9 × 3.1 ≈ 88 mm. Since the cross-section is constant, the hydrodynamic resistance is proportional to the channel length, and the serpentine is modeled as an equivalent straight channel of length *L_tot_* we consider that *w* ≫ ℎ.

In our device no external pump or pressure is required to circulate the liquid, making it simple to use, accessible and easy to integrate in well plates. Pump-free microfluidics are extensively studied in the context of “lab-on-chip” devices^[24]^ and various methods have been developed relying on different physical mechanisms, such as capillary forces, surface tension, gravity, or air transfer^[24–26]^. During the initial filling phase flow is driven by capillary forces, which depend on the liquid-air surface tension *γ*, channel dimensions width *w* and height ℎ, and contact angles *θ* with the walls^[27]^. The capillary pressure, *P_capillary_* is the Young–Laplace pressure drops across the meniscus, whose curvature in each direction is set by the contact angles on the walls (right, left top and bottom): 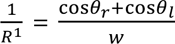 and 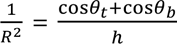, with 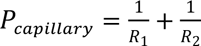. The pressure 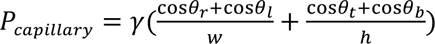 induces a Poiseuille flow with average velocity 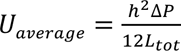 in the rectangular channel of length *L_tot_*, where *η* is the dynamic viscosity and *ΔP* ≈ *P_capillary_* ^[28]^. The filling time *τ_fill_*, defined as the time for the liquid to travel the channel length *L_tot_*, can be approximated as *τ_fill_*, = *L_tot_*⁄*U_average_*, yielding an expression highly sensitive to channel geometry and surface properties. Based on these considerations, an additional plasma treatment is applied before filling to maximize surface hydrophilicity and minimize contact angles. For a 70% ethanol solution at 25°C (*γ* = 25.01 *mN*⁄*m*, *η* = 1.2 *mPa*. *s*), assuming complete wettability (*θ* ≈ 0°), the theoretical model predicts a capillary pressure of approximately 280 *Pa* and a *τ_fill_* of 10 *s*.

Once filled, fluid renewal is driven by hydrostatic pressure Δ*P_ℎydro_* = *ρg*(*H*₁ − *H*₂), where *H*₁ and *H*₂ are the liquid heights in the inlet and outlet reservoirs^[24]^.With *H*₁ = 3.5 *mm* and *H*₂ = 0, we obtain Δ*P_ℎydro_* = 34 *Pa*, 8 times smaller than the capillary pressure, indicating medium exchange is slower than initial filling. The renewal time depends on the hydrostatic pressure and hydrodynamic resistance *R*_ℎ_ of the chip. The hydrodynamic resistance^[29]^ of a rectangular channel of dimensions *w*, ℎ and *L* is 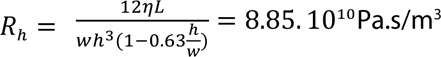. For our geometry, the time for the first drop to reach the outlet reservoir is 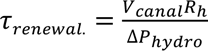 with V the volume of the canal giving *τ_renewal_* = 72.6 *s* in water.

#### 2.2. Experimental characterization of fluid flow

To assess the fluidic behaviour and operational reliability of our platform, we characterized flow dynamics during both chip initial filling and medium renewal. Initial priming with 70 % ethanol was monitored by bright-field time-lapse microscopy (supporting **movie 1**), tracking the liquid front progression through the serpentine microchannel network (**Fig. SI3**). The position *x* of the flow along the channel of a constant surface *S* = *w*ℎ and volume *V* = *w*ℎ*x* follow the equation 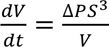 with a variation in speed proportionally inverted to 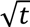. The maximum initial velocities of 75-70 mm/s rapidly decreasing to a stable plateau of 7-10 mm/s within the first second (**Fig. 2A**). This stabilization could reflect the balance between the driving pressure (capillary and hydrostatic contributions from the inlet reservoir) and the viscous resistance of the microchannels. Complete filling of the 88 mm channel length occurred within approximately a *τ_fill_* = 10 *s*, demonstrating efficient chip filling. It is in the same range than the analytical model despite the approximations made regarding the geometry of the microwells, the serpentine structure, and the actual hydrophilicity. We observed consistent flow behaviour across the channel width, with left, right, and central portions of the liquid front advancing at comparable rates (mean velocities: 11.0-12.0 mm/s over the entire filling process) see the supporting information. Minor oscillations in velocity were detected during plateau phase, particularly at channel turns, likely reflecting momentary pressure redistributions as fluid moves through the serpentine geometry. These variations did not affect overall filling uniformity or reproducibility. Medium exchange performance was evaluated using FITC (0.2 mM) as a fluorescent tracer in PBS (supporting **movie 2** and **Fig. SI.4**). Reservoirs were first empty and fresh solution was introduced by adding 100 µ*L* to the inlet reservoir. A kymograph was made based on 211 region-of-interest (ROI) positioned (**Fig. SI.5A-B-C**) along the channel. It confirms progressive and uniform medium displacement, with normalized fluorescence per ROI following sigmoidal kinetics (**Fig. SI.5D**). Despite fluctuations due to the serpentine shape, the front fit overall linearly the log of flow velocity function of time (**Fig. 2B**). During the medium exchange, the speed ranged from 7 to 3 *mm*/*s*, slower than initial filling but sufficient for complete medium replacement following a decreasing exponential model 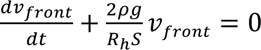. The entire chip volume is exchanged within 40.0 ± 1.5 *s*, with fluorescence intensity reaching equilibrium across all channel regions.

**Fig. 2:**
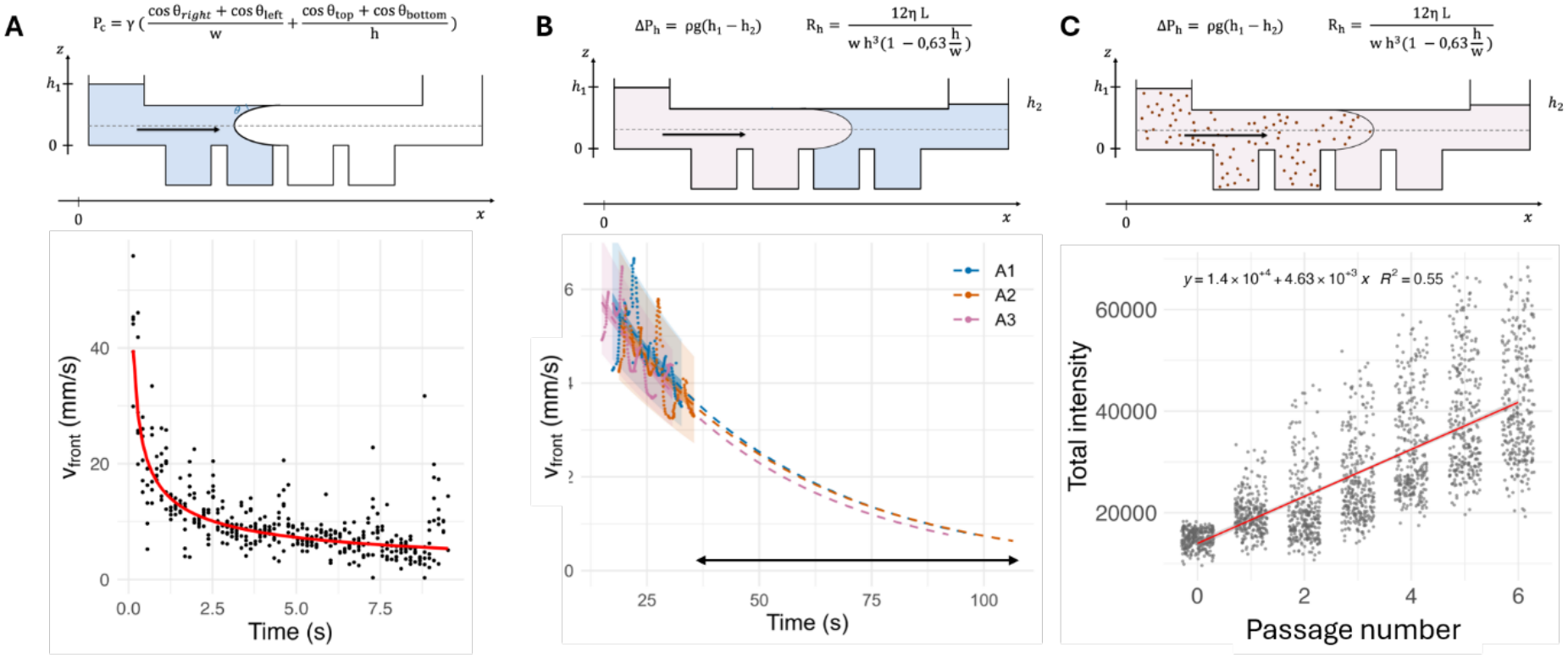
Characterization of the different filling regimes within the chip: filling, renewing, seeding. (A) Schematic representation of the initial filling, driven by capillary pressure at the air/liquid interface; Mean front velocity during initial filling measured experimentally, linear regressions of the log of the speed function of the log of time, n = 5 chips; (B) Schematic representation of fluid exchange during medium renewal, governed by the hydrostatic pressure and the hydraulic resistance of the channel; Exponential decay of mean front velocity during medium renewal, measured experimentally; symbols show experimental data; the dashed line shows the exponential model obtained by linear regression of lnv versus t; the shaded region denotes the 95 % confidence interval of the fitted model, it gives a characteristic time of 40.0 ± 1.5 s with a maximum speed of 8.51 ± 0.24mm/s, n = 3 chips; the region covered by the double arrow shows the model prediction fitted for each well; (C) Schematic representation of cell sedimentation into the microwells during cell seeding; Total intensity versus passage number for microwells after one injection. Points: individual microwells total fluorescence; red line: linear regression of the mean intensity for each passage function of passage number (band: 95 % CI), Pearson correlation test p-value is < 2.2e^−1^^6^.

#### 2.3. Cell loading into microwells by sedimentation

To assess the relevance of our platform for spheroid formation, we selected two cell lines well known for their ability to form spheroids: HCT116 and CT26, adherent human and mouse colon cancer cell lines, respectively. Cell seeding was performed from both the inlet and outlet of each channel to promote homogeneous cell distribution along the channel using an «back & forth» process (**Fig. 2C**). The objective was to minimise the gradient of cell sedimentation that could occur when loading cells from a single reservoir. A cell suspension of 4.10⁶ *cells*⁄*mL* (160 µ*L* per side) was introduced through the «back & forth» process before rinsing. It was assumed that the cells were homogeneously distributed across the channels and microwells. Several approaches were considered to determine the number of cells in each microwell. First, nuclear staining of cells was tested. However, the cells did not display homogeneous staining intensity, making it impossible to estimate the number of cells from the ratio of the total fluorescence of a microwell to the mean intensity of a single nucleus. It was also not possible to segment individual nuclei from z-stack acquisitions because the resolution permitted by the chip working distance was insufficient to distinctly image densely packed cells. Images were acquired after each injection, with the entire chip visualised imaged so that all microwells could be seen (**Fig. SI.6A**). It was possible to assess an increase in fluorescence intensity. After each injection; 6 injections in total, 3 per reservoir using the ‘«back & forth»’ process (experimental), a linear increase in the number of cells in each microwell was observed (**Fig. 2C**), and the trend line indicated an increase of ≈ 4.6 × 10³ arbitrary units per injection. We were able to determine which microwells filled up more quickly or contained a high number of cells during chip reconstitution, based on the results from the microwell ROIs. Analysis after each filling stage reveals that the microwells located in the corners were filled with more cells than those in the centre of the rectangle (**Fig. SI.6B**). Microwells at the channel turns exhibited greater intensity variation than those in the straight central sections **(Fig. SI.6C, Fig. SI.6D**). As the chip design did not permit counting the cells in the chip by microscopy, the number of cells per microwell was assumed to be proportional to the level of total fluorescence per well. By recording the sedimentation in a few microwells we were able to estimate a plateau in the fluorescence intensity after 150 seconds for each passage (**Fig. SI.6E)**. After the non-sedimented cells were rinsed out of the microchannels, the chips were opened and the spheroids in the microwells were gathered for cell counting. This yielded approximately 1200 cells per microwell for HCT116 and 500 cells per microwell for CT26 (**Fig. SI.7**). The observed variability can be attributed to several factors, including differences in sedimentation and adhesion behaviour during seeding for the two cell lines, cell density, and partial cell loss during rinsing. For both cell lines, this range still falls within the cell numbers commonly reported for spheroid formation^[30,31]^, and is expected to produce spheroids of a maximum size of 200 µ*m* of diameter. It should be noted that these values correspond to an average over all microwells of a chip and may not reflect local variations in seeding along the channel, which are discussed in the following part. Since the initial cell number is determinant for spheroid size, compactness and growth, future work should assess the influence of seeding density by testing a range of cell concentrations.

### 3. Viability and morphology of the spheroid over time

The cell lines HCT116 and CT26 have been shown to form spheroids in various microfluidic contexts, such as pyramidal microwells, microfluidic-based electrochemical sensor platforms, or microdroplet arrays^[32–34]^. Most of these devices assess spheroid morphology and viability through imaging and immunofluorescence. These approaches remain imprecise due to the limited contrast in the spheroid core and the complexity to segment all constituent cells. Here, morphology was assessed at different time points using Hoechst staining and epifluorescence microscopy while viability was assessed using flow cytometry.

To characterise and compare spheroid morphology of HCT116 and CT26 cell lines, two parameters were analysed: area and circularity 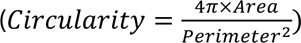, presented in **Fig. 3A-B**, using a custom-in-house algorithm (**Fig. SI.8**). Between day 0 and day 2, both cell lines showed clear cell shrinkage and aggregation, reflecting the initial compaction phase of spheroid formation. After 2 days of culture, the spheroids occupied approximately 40 % of the microwell area for both cell lines, without significant differences. Circularity remained above 0.6, indicating round, compact aggregates. The normalised spheroid area was slightly larger for CT26, attributable to the fibroblastic behaviour of these cells. By contrast, the HCT116 spheroids had a higher average circularity, with round shape and smooth edges, unlike the irregular edges of CT26 spheroids. Spheroid size was not uniform along the serpentine channel. Indeed, the four microwells immediately downstream of each turn contained larger spheroids (**Fig. SI.9)**. Since all microwells have the same geometry and culture conditions, this suggests that more cells were loaded into these microwell, confirming the observation made during seeding (**Fig. 2C**). We attribute this to hydrodynamic effects downstream of each turn: decelerating cells roll along the channel and are preferentially trapped in microwells within 1.4 mm of the turns – see **movie 3**. This local variation was not visible in the average cell counts (**Fig. SI.7).** Lowering the seeding flow rate or placing the microwells further from the turns could improve seeding homogeneity. We observed no change in diameter or surface area, which seems to indicate that the spheroid has not grown. This may be due to the large number of cells seeded at day 0 (see cell seeding section), to the microwell geometry, which physically constrains growth, and to the dynamic flow, which enhances nutrient and oxygen delivery compared with static culture. The resulting spheroids remained compact and morphologically homogeneous, with diameters consistent with those reported in the literature (∼150 µm after 7 days).

**Fig. 3.**
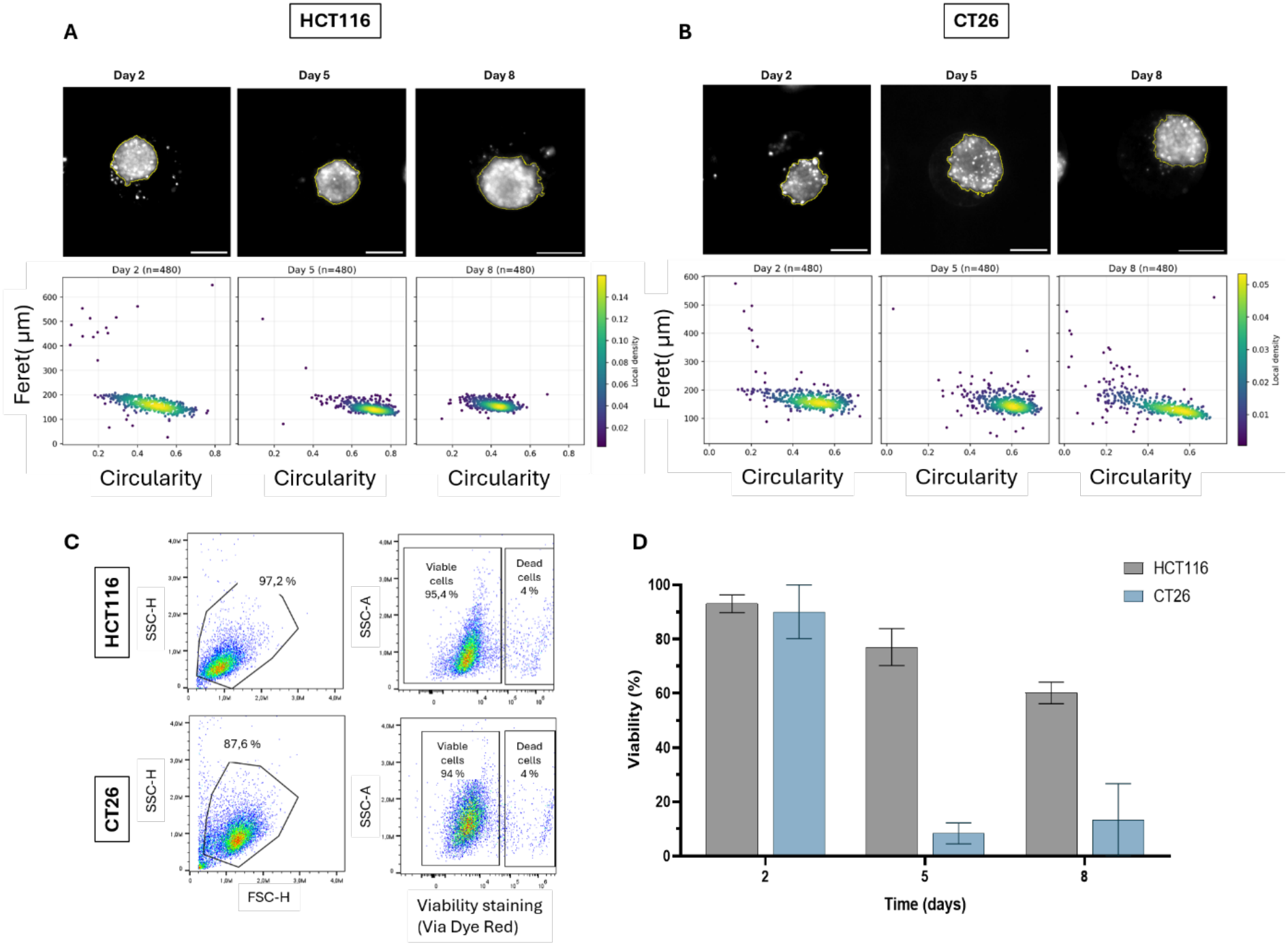
Morphological and viability characterization of HCT116 and CT26 spheroids over time: (A) Representative images of spheroid morphology over time, segmented using an in-house algorithm based on Hoechst staining. Scale bar: 100 µm; (B) Feret diameter and circularity of HCT116 and CT26 spheroids over time, extracted with the high-content image analysis pipeline; (C) Representative flow cytometry dot plots showing the gating strategy: cell population identification (SSC-H vs FSC-H), singlet selection (FSC-A vs FSC-H) and viability assessment, with dead cells identified by ViaDye Red staining (SSC-A vs ViaDye Red); (D) Viability of HCT116 and CT26 spheroids over time, n = 8. Error bar: mean ± SD.

Cell viability, quantified by flow cytometry, was close to 100% for both HCT116 and CT26 at day 2, indicating good adaptation of both cell lines to chip culture **(Fig. 3C)**. By day 5, viability had decreased in both lines: HCT116 maintained relatively high viability (∼70-75%), whereas CT26 dropped sharply (∼10-15%), suggesting a higher sensitivity of CT26 to prolonged culture in the chip. At day 8, viability continued to decline: HCT116 retained ∼60– 65%, while CT26 viability was nearly lost. These results demonstrate a progressive decrease in cell viability over time in the chip, HCT116 appears more adapted to prolonged culture on chip, whereas CT26 shows a rapid, time-dependent loss of viability. This outcome is unexpected, as CT26 cells are generally considered robust under standard culture conditions. Bright-field imaging further showed that CT26 spheroids were less cohesive than HCT116 spheroids, as mentioned above, consistent with the low viability measured by flow cytometry. Some studies suggest that a too-high seeding density can make spheroid instable or flatter^[35]^ and may inhibit or slow their growth^[36]^. In contrast, if the number of cells is insufficient, this could lead to the formation of aggregates with less defined contours that are not compact enough to promote the growth. Some studies report a convergence in size, regardless of the number of cells seeded, achieved by adjusting the culture duration. We hypothesize that the high number of cells per microwell, combined with fast aggregation (< 24 h), depletes nutrients and oxygen and leads to waste accumulation. CT26 cells, which proliferate quickly, may be more affected. To test this hypothesis, preliminary results with CT26 are presented in **Fig. SI.10**, comparing the previously use cell concentration of 4 million cells/mL with concentrations 2 million cells/mL. In these experiments, lowering the initial cell concentration improved CT26 viability at D8 with 60 % of viability and yielded more compact spheroids. This suggests that cell density is the main factor limiting CT26 survival in the chip. Future work should determine the optimal seeding density for each cell line, and explore more frequent medium renewal or alternative medium compositions.

### 4. 3D structure validation

Despite the widespread use of spheroids, obtaining optimal imaging without altering the object or its overall structure remains difficult. One of the reference methods is confocal microscopy, but it only allows penetration through a few cell layers and requires sample immobilisation, which is itself challenging^[37]^,^[38]^. Faced with these constraints, we compared in situ confocal microscopy, without any additional immobilization step, with ex situ light-sheet microscopy performed after sample recovery. After 4 days of culture, confocal imaging performed directly inside the chip revealed compact 3D structures with diameters of 70 µm for CT26 and 110 µm for HCT116, with thicknesses of 90 µm **(Fig. 4A)** and 65 µm (**Fig. 4B)** respectively. The compact morphology confirms that anti-adhesion treatment and gravity-driven flow maintain adequate culture conditions for 3D cell aggregation. Both cell lines remained below the typical diffusion limit (∼500 µm) beyond which necrotic cores form, suggesting sufficient oxygen and nutrient penetration while maintaining cell-cell interactions^[39]^. The presence of dispersed cells around the spheroids, particularly visible for HCT116, may result from incomplete aggregation, apoptosis, or detachment during medium renewal². Volumes measured from 3D segmentation of confocal stacks (**Fig. SI.11**) were similar for both cell lines, at approximately 5.5 × 10⁵ µm³ (**Fig. 4C)** corresponding to an equivalent spherical diameter of about 100 µm. This value is lower than the maximum Feret diameter measured in 2D, indicating that the spheroids are not perfectly spherical. HCT116 spheroids appear flattened along the optical axis, whereas CT26 spheroids appear elongated along it. Part of this difference may also come from the 3D segmentation itself. Axial resolution and light attenuation deep in the sample tend to blur the lower boundary of the object, which can lead to underestimation of its volume. The successful combination of clearing and confocal imaging performed directly within the chip demonstrates that the device can accommodate viscous clearing reagents in addition to standard culture medium, enabling *in situ* imaging without manipulating or extracting the spheroid. This capability could be essential for longer culture periods, during which larger, denser spheroids would require optical clearing and light-sheet microscopy to ensure full-depth imaging and marker penetration. To this end, after 9 days of culture spheroids were retrieved from the plate, cleared, embedded in an agarose cube and imaged by LSM (**Fig. 4D**). This allowed visualisation of an HCT116 spheroid measuring 100 µm in diameter and 130 µm in height (**Fig. 4E**). These measurements were slightly higher than those obtained by confocal microscopy (**Fig. 4F**), which underestimates spheroid volume by roughly 2.5–3-fold-fold owing to signal attenuation at depth caused by the larger working distance (800 µm). With both techniques, we were able to assess spheroid formation and 3D organisation, reflecting effective cell aggregation in the microwells. This downstream analysis also confirmed that our devices can be opened to retrieve intact spheroids.

**Fig. 4:**
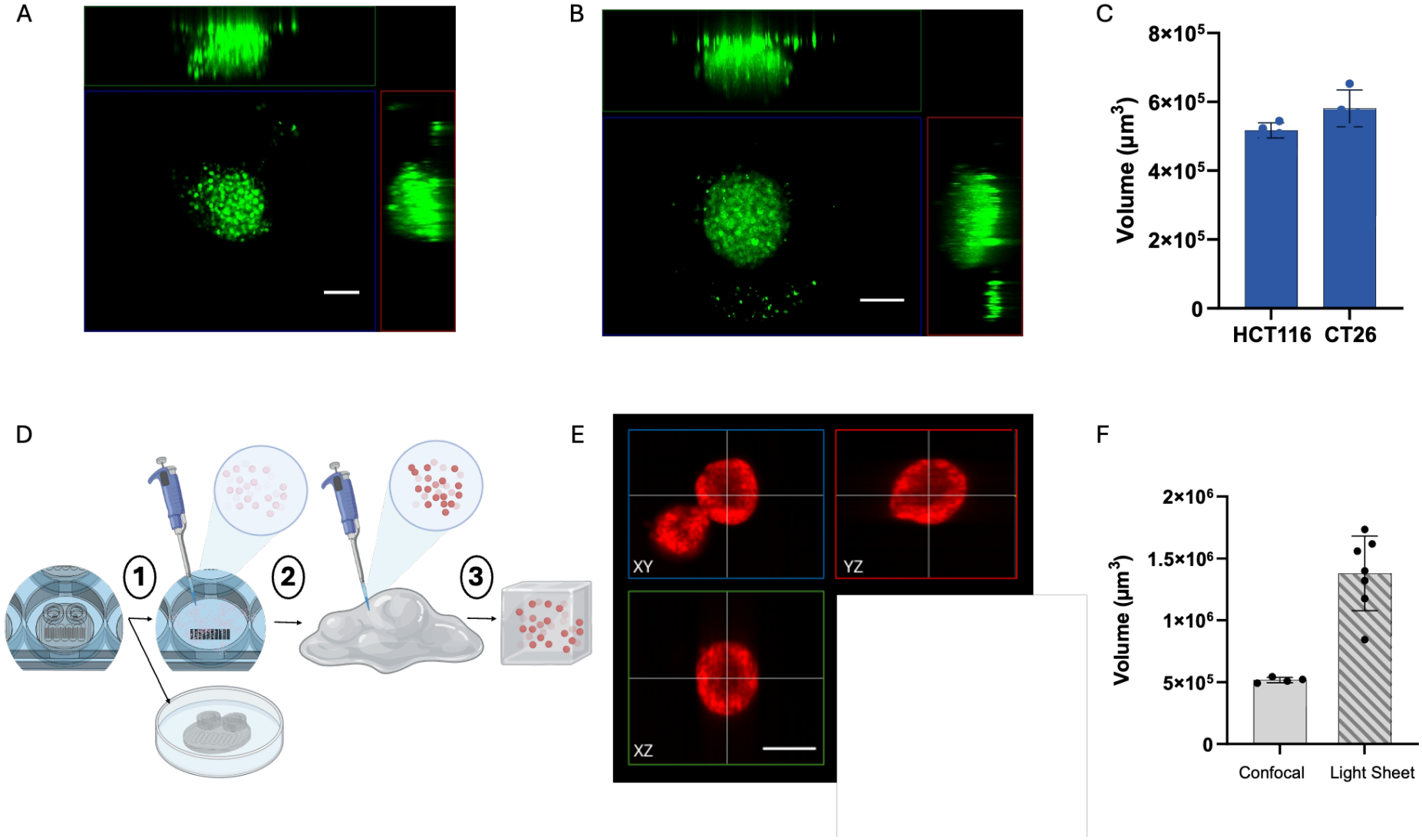
Three-dimensional characterization of colorectal tumour spheroids by confocal and light sheet microscopy. A–B) Representative orthogonal views of CT26 (A) and HCT116 (B) spheroids labelled with sytoxgreen and imaged by confocal microscopy in situ. The central panel (blue) shows the XY plane, and the top (green) and right side (red) panels show the XZ and YZ planes. Scale bars 100 µm; (C) Spheroid volume of HCT116 and CT26 spheroids measured from confocal acquisitions where mean volumes were approximately 5.2 × 10⁵ µm³ (HCT116) and 5.8 × 10⁵ µm³ (CT26) each dot represents one spheroid (n = 3 – 4); (D) Schematic of sample preparation for light sheet imaging. (1). Spheroids formed in the microfluidic chip are retrieved and the device can be recycled^[40]^. (2). Spheroids are collected by pipetting stain with beta catenin and embedded in an agarose gel (2%). (3.) The hydrogel block is cleared and mounted for light sheet acquisition; (E) Orthogonal views (XY, YZ and XZ) of a representative spheroid labelled with beta catenin and imaged by light sheet microscopy Signal is visible throughout the spheroid thickness. Scale bar: 100 µm; (F) Comparison of spheroid volumes measured by confocal microscopy (≈ 5.2 × 10⁵ µm³, n = 4) and by light sheet microscopy (≈ 1.4 × 10⁶ µm³, n = 7) for HCT116 spheroids.

### 5. Expression of the cell junction molecules

The spheroid model is relevant because it can mimic cell-cell interactions more accurately^[41,42]^. We therefore performed immunostaining of β-catenin, a core component of adherents junctions, both to validate on-chip immunostaining and to assess the presence of junction-associated proteins within our spheroids. First, the signal was mapped well by well across the 600 microwells of each chip (**Fig. 5A**). The secondary-only control chip displayed a uniformly low signal, whereas both chips stained with primary and secondary antibodies showed a consistently higher signal over the entire array. Staining was homogeneous across the chip and reproducible between the two stained chips, so the antibodies reached all wells. Only a slight increase in intensity was observed in the outermost column, and a few isolated wells showed low signal, likely corresponding to segmentation artefacts or small spheroids as shown in **Fig. SI.12A**. At the single-spheroid level, a dot-plot representation (**Fig. 5B**) revealed two clearly distinct populations profile. Stained spheroids exhibited a median β-catenin signal 3.7-fold higher than secondary-only controls, with no overlap between the two populations. The compactness of each population indicates that staining was homogeneous among spheroids within a chip. This increase in β-catenin signal over the control was observed in all three independent experiments (**Fig. SI.12B**). In addition, z-stack imaging of spheroids retrieved from the chip and stained off-chip showed that β-catenin was detected throughout the spheroid volume, from *z* = 0 to *z* = 131 µ*m* (**Fig. 5C**) using light-sheet imaging. On-chip immunostaining is therefore specific and reproducible (*n* = 3) and can be quantified for each spheroid. β-catenin staining showed both membrane and cytoplasmic localisation, the membrane fraction being consistent with its involvement in cell–cell junctions, while the cytoplasmic pool likely reflects its role in Wnt/β-catenin signalling. E-cadherin staining was also performed on the HCT116 and CT26 cell lines, but no specific signal was detected under our conditions. This result is consistent with the literature for the CT26 cell line, which is described as not expressing E-cadherin and exhibiting a mesenchymal phenotype^[43]^. For HCT116, the data are more variable, with some studies reporting E-cadherin expression^[44,45]^ depending on culture conditions and the experimental context^[46]^. We cannot tell whether the absence of signal comes from low E-cadherin expression or from the antib ody itself.

**Fig. 5:**
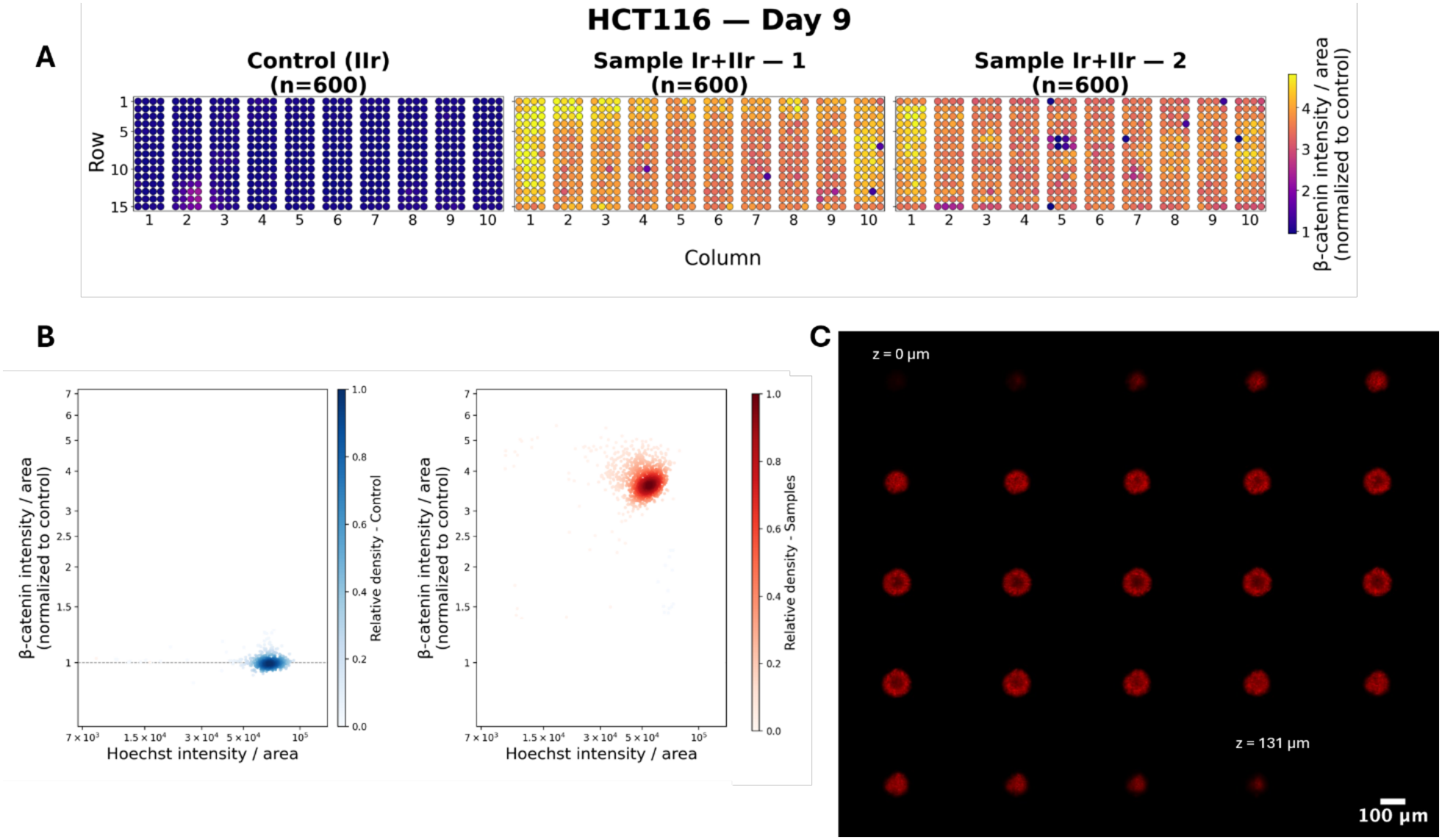
Whole chip assessment of the cell-cell junction staining (β-catenin): (A) Well-by-well map of β-catenin intensity for HCT116 spheroids at day 9, showing the spatial distribution of the signal across the chip, n = 600 wells per chip. Intensity was normalized to spheroid area and expressed relative to the median of the control chip. (B) Cytometry-like density plot of the β-catenin intensity in the spheroids versus their Hoechst intensity, separating stained spheroids (Ir+IIr, red) from control spheroids (IIr only, blue). Both intensities were normalized to spheroid area, and β-catenin was further normalized to the median of the control (log scale). Color scales indicate the relative density of spheroids within each group; (C) Immunofluorescence z-stack of an HCT116 spheroid cultured on chip, retrieved and stained for β-catenin off-chip, from z = 0 to z = 131 µm (scale bar: 100 µm). Panels A and B show one representative experiment out of three independent experiments (see Fig. SI11).

## Discussion

Several microfluidic devices have already been developed for spheroid culture and drug testing making, it possible to generate and treat many uniformly sized spheroids, then analyse them *ex situ* by flow cytometry.^[16]^. Our approach first is first distinguished by its material choice, leading to several major changes in terms of fabrication and biological characterisation. PDMS is widely used as a chip material because it is easy to prototype and familiar to the community. However, among other drawbacks, it absorbs and releases small hydrophobic molecules^[47]^. This is a major concern for drug screening, since many anticancer compounds are hydrophobic and prepared in DMSO. Their effective concentration at the spheroid may therefore be lower than the nominal concentration, thereby biasing IC50 estimates. By machining the microwells directly into a standard culture plate made in PS with a PS-like chip, our device avoids this issue and retains a tissue-culture-treated surface already familiar to biologists and known to support cell culture efficiently It also remains compatible with existing equipment (inverted microscopes, plate readers and holders). Imaging through the thin plate bottom (< 800 µm thick) avoids the curved interfaces of droplets and the thick optical path of PDMS assemblies. This is a key advantage for adoption in laboratories without cleanroom facilities or specific microscopy requirements. CNC milling avoids cleanroom photolithography and allows the geometry to be modified quickly from one iteration to the next by changing microwells diameter, depth or number. Preliminary experiments were conducted to evaluate the homogeneity of microwells with varying depths and their ability to support the formation of spheroids (**Fig SI.13**). Our SBC is cost effective and easy to emboss, with a possibility to reuse it up to 3 times^[40]^. Preliminary results on re-use showed that there appeared to be no variation between uses in terms of cell viability (**Fig. SI.14B**). Profilometry showed that microwell depth is homogeneous, and that surface roughness left by CNC milling does not appear to affect optical quality and microwell-to-microwell reproducibility, a prerequisite for HCI, though this could be adapted if needed^[48]^.

Compared with existing approaches, our device offers a combination of simplicity, accessibility and optical quality. Unlike PDMS microwell devices, our chip is integrated into the culture plate itself and operates using standard pipetting techniques^[16]^. Regarding culture duration, we can grow spheroids up to 8 days, while nanolitre-scale confinement of anchored droplets or hanging drop devices restricts culture duration to 24–72 hours despite the possibility to do high-content analysis^[14,49,50]^. Other devices rely on pumps and tubing and are vulnerable to air bubbles, blockages or sterility issues, and may require oil phase and surfactants^[14,51]^ while the serpentine chip is based on passive pumping and hydrostatic pressure equilibrium. This makes it easy to use for cell culture.

The serpentine geometry ensures a homogeneous and reproducible delivery of cells to all microwells except those at the turns, as quantified by the propagation of a fluorescent front and a custom segmentation algorithm. These microwells represent at least 80 of the 600 wells (about 13%). This heterogeneity is due to Dean vortices at the turns, where the flow profile differs from that in straight sections^[52]^. With cell sedimentation, it increases the number of cells sedimenting in these wells **– see movie 4**. As their position is known, the wells located in the turns can be either excluded from the analyses, which leaves about 520 uniform wells per plate, or included, noting that their initial cell number is higher. To maximise the number of wells, the chip geometry can be optimised so that microwells are located only in the straight sections of the channel.

We showed that the device allows the formation of uniformly sized spheroids from HCT116 and CT26 colorectal cancer cells and that spheroids are viable with adjustments of cell seeding concentration over 8 days of culture. We have also begun growing spheroids from other cell lines, and the seeding concentration will be adjusted to extend viability over time for each cell type **(Fig.SI.14A**). The spheroids formed in our device showed a size distribution *Coefficient Variation*: *CV* = 12.3 % (mean of the two cell lines of the 3 time points, turns included ; *CV* = 11.7% with the turns excluded), comparable to the values reported for the hanging drop method (*CV* 10 − 15 %^[53]^) and much lower than those reported for non-adherent surfaces (40 − 60 %)^[53]^. Spheroid size strongly influences drug penetration, oxygen and nutrient supply, and therefore treatment sensitivity. A homogeneous size distribution limits inter-spheroid variability and makes dose-response curves and IC50 values more reproducible and comparable between conditions and between studies.

Unlike *in vivo* models, the platform enables live imaging and non-invasive monitoring of spheroid growth thanks to its compatibility with conventional microscopy. It also allows testing several conditions in parallel, with smaller volumes of reagents. It operates with as little as 30 µ*L* of reagent per chip, equivalent to 0.05 µ*L* per spheroid this represents a 17-fold and 7-fold reduction in reagent volume compared to a standard 48-well plate and 96-well plate, respectively, making the ship particularly attractive for studies involving costly compounds. The use of the murine CT26 line, which is syngeneic to BALB/c mice, will make it possible to compare ex vivo responses directly with in vivo responses obtained in the same tumour model. This comparison will be essential to establish the predictive value of the device and asses its relevance in drug testing.

The current version of the platform nevertheless has several limitations, including reproducible variations in microwell depth linked to manual z-axis zero adjustment, and lower gas permeability in Flexdym compared to PDMS, making oxygenation dependent on open reservoirs. Regarding spheroids, they are formed from tumour cell lines alone, which do not reproduce the cellular complexity of the tumour microenvironment, which includes cancer-associated fibroblasts (CAFs)^[54]^, endothelial cells and immune cells. This is currently a drawback for the evaluation of therapies that target tumour–stroma or tumour–immune interactions, such as immune checkpoint inhibitors^[55–57]^. Second, spheroid evolution over prolonged culture (> 8 days) has not yet been characterised in detail, including the risk of hypoxia in the centre of the serpentine channel and proliferation gradients or phenotype changes, all parameters known to strongly influence treatment response Third, the physical parameters of the device (well diameter and depth, channel dimensions, frequency of medium exchange) were chosen for maximise the number of spheroids while ensuring viability over 8 days of culture with spheroid sizes kept below 500 µm in diameter to avoid necrotic core formation. Their influence on spheroid size, nutrient and oxygen supply, and the kinetics of drug exposure remains to be studied in the future studies. Finally, despite the already large number of replicates, compare to commercially available device, throughput remains limited to 600 wells (6 conditions per plate). Regarding these limitations, integrating co-cultures with immune cells, or using tumour fragments and patient-derived organoids, will be the next orientations of the study and would bring the model closer to the physiological complexity of colorectal tumours. Systematic comparison of ex vivo and in vivo responses in the CT26 model will be needed to evaluate the predictive value of the microfluidic platform. Another perspective is to parallelise the serpentine channels in 10 independent channels within a single chip, will make it possible to develop high-throughput versions of the device even more suitable for testing drug combinations.

In conclusion, this study demonstrates the feasibility of a simple, low-cost and customisable PDMS-free microfluidic platform integrated into a standard 6-well plate for the high-throughput formation and culture of tumour spheroids. By enabling both on-chip and off-chip analyses while remaining compatible with conventional laboratory equipment, this platform represents an accessible tool for advancing 3D in vitro models and supporting the 3R principles in preclinical oncology research.

## Data availability

Supplementary information (SI) and 4 movies are available. The data for this article plots can be found on https://github.com/HugoSalmon/26Schreiber.

## Acknowledgement

J.S. and H.S. contributed equally to this work. This research was funded by the French National the Université Paris Cité via the Initiative d’Excellence Idex Emergence (IDXD7-CITOC). The microscopes and macroscope were funded by DIM BIOCONVS Région Ile de France (projects HCS-Mochi and MisoSoup) as well as DIM ITAC Région Ile de France (project Minions) and by Fondation Maladies Rares (Prix Alnylam (2024)_061001). Light sheet experiments were performed at the SCM facility of BioMedTech Facilities, INSERM US36, CNRS UAR2009. The authors acknowledge Valentin Pierrat at the mechanical workshop core facility of BioMedTech Facilities Université Paris Cité for the 3D prototyping. The authors thank the staff of UMR 7162 MPQ clean room, the IPGG platform for the easy access to the platform from Université Paris Cité, Dmitri Ayollo from NABI UMR 8175 for help on the confocal microscopy, Ali Jalil from SPPIN UMR 8003 for the discussions on sample clearing, Oscar Sans for his preliminary work on the finite element model of the hydrodynamics and the biomedical engineering students for working on the preliminary biofablab projects.

## References

[1] “Cancer colorectal,” can be found under https://www.who.int/fr/news-room/fact-sheets/detail/colorectal-cancer, n.d.

[2] H. Sung, J. Ferlay, R. L. Siegel, M. Laversanne, I. Soerjomataram, A. Jemal, F. Bray, CA Cancer J Clin 2021, 71, 209.

[3] B. Nordlinger, H. Sorbye, B. Glimelius, G. J. Poston, P. M. Schlag, P. Rougier, W. O. Bechstein, J. N. Primrose, E. T. Walpole, M. Finch-Jones, D. Jaeck, D. Mirza, R. W. Parks, M. Mauer, E. Tanis, E. Van Cutsem, W. Scheithauer, T. Gruenberger, EORTC Gastro-Intestinal Tract Cancer Group, Cancer Research UK, Arbeitsgruppe Lebermetastasen und–tumoren in der Chirurgischen Arbeitsgemeinschaft Onkologie (ALM-CAO), Australasian Gastro-Intestinal Trials Group (AGITG), Fédération Francophone de Cancérologie Digestive (FFCD), Lancet Oncol 2013, 14, 1208.

[4] S. Benoist, A. Brouquet, C. Penna, C. Julié, M. El Hajjam, S. Chagnon, E. Mitry, P. Rougier, B. Nordlinger, J Clin Oncol 2006, 24, 3939.

[5] S. Lohani, H. Cooper, X. Jin, B. P. Nissley, K. Manser, L. H. Rakes, J. J. Cummings, S. E. Fauty, A. Bak, Journal of Pharmaceutical Sciences 2014, 103, 3007.

[6] A. Rehman, S. K. Panda, M. Torsiello, M. Marigliano, C. C. Tufano, A. Nigam, Z. Parveen, G. Papaccio, M. La Noce, Stem Cells Transl Med 2024, 13, 1178.

[7] Z. N. Abbas, A. Z. Al-Saffar, S. M. Jasim, G. M. Sulaiman, Sci Rep 2023, 13, 18380.

[8] C. Silva-Almeida, M.-A. Ewart, C. Wilde, Semin Cell Dev Biol 2020, 98, 98.

[9] A. Poggi, F. Villa, J. L. C. Fernadez, D. Costa, M. R. Zocchi, R. Benelli, Cancers (Basel) 2021, 13, 3417.

[10] A. Tevlek, S. Kecili, O. S. Ozcelik, H. Kulah, H. C. Tekin, ACS Omega 2023, 8, 3630.

[11] A. Khademhosseini, R. Langer, Biomaterials 2007, 28, 5087.

[12] S. Yoon, D. Kilicarslan You, U. Jeong, M. Lee, E. Kim, T.-J. Jeon, S. M. Kim, Biosensors (Basel) 2024, 14, 55.

[13] F. Monjaret, M. Fernandes, E. Duchemin-Pelletier, A. Argento, S. Degot, J. Young, J Lab Autom. 2016, 21, 268.

[14] A. Saint-Sardos, S. Sart, K. Lippera, E. Brient-Litzler, S. Michelin, G. Amselem, C. N. Baroud, Small 2020, 16, 2002303.

[15] H.-W. Wu, Y.-H. Hsiao, C.-C. Chen, S.-F. Yet, C.-H. Hsu, Molecules 2016, 21, 882.

[16] B. Patra, C.-C. Peng, W.-H. Liao, C.-H. Lee, Y.-C. Tung, Sci Rep 2016, 6, 21061.

[17] M. Abarashi, C. J. Fallone, T. A. Peterson, Y. Yang, H. Krowicki, R. Chermat, E. Refet-Mollof, K. Riabowol, T. Gervais, P. Wong, A. Golestani, NMR in Biomedicine 2027, 40, e70447.

[18] H. Salmon, M. R. Rasouli, N. Distasio, M. Tabrizian, Engineering Reports 2021, 3, e12361.

19. J. Lachaux, H. Salmon, F. Loisel, N. Arouche, I. Ochoa, L. L. Fernandez, G. Uzan, O. Mercier, T. Veres, E. Roy, Advanced Materials Technologies 2019, 4, 1800308.

[20] S. H. North, E. H. Lock, C. J. Cooper, J. B. Franek, C. R. Taitt, S. G. Walton, ACS Appl. Mater. Interfaces 2010, 2, 2884.

[21] Y. Al-Kofahi, A. Zaltsman, R. Graves, W. Marshall, M. Rusu, BMC Bioinformatics 2018, 19, 365.

[22] D. Legland, I. Arganda-Carreras, P. Andrey, Bioinformatics 2016, 32, 3532.

[23] P. Han, D. M. Bartels, J. Phys. Chem. 1996, 100, 5597.

[24] V. Narayanamurthy, Z. E. Jeroish, K. S. Bhuvaneshwari, P. Bayat, R. Premkumar, F. Samsuri, M. M. Yusoff, RSC Adv n.d., 10, 11652.

[25] L. Xu, A. Wang, X. Li, K. W. Oh, Biomicrofluidics 2020, 14, 031503.

[26] A. Olanrewaju, M. Beaugrand, M. Yafia, D. Juncker, Lab Chip 2018, 18, 2323.

[27] H. Tachibana, M. Saito, K. Tsuji, K. Yamanaka, L. Q. Hoa, E. Tamiya, Sensors and Actuators B: Chemical 2015, 206, 303.

[28] E. Delamarche, A. Bernard, H. Schmid, A. Bietsch, B. Michel, H. Biebuyck, Journal American Chemical Society 1998, 120, 500.

[29] J. W. Parks, H. Cai, L. Zempoaltecatl, T. D. Yuzvinsky, K. Leake, A. R. Hawkins, H. Schmidt, Lab Chip 2013, 13, 10.1039/c3lc50818h.

[30] S. K. Singh, S. Abbas, A. K. Saxena, S. Tiwari, L. K. Sharma, M. Tiwari, BioTechniques 2020, 69, 333.

[31] O. Sirenko, T. Mitlo, J. Hesley, S. Luke, W. Owens, E. F. Cromwell, ASSAY and Drug Development Technologies 2015, 13, 402.

[32] A. Beghin, G. Grenci, G. Sahni, S. Guo, H. Rajendiran, T. Delaire, S. B. Mohamad Raffi, D. Blanc, R. de Mets, H. T. Ong, X. Galindo, A. Monet, V. Acharya, V. Racine, F. Levet, R. Galland, J.-B. Sibarita, V. Viasnoff, Nature Methods 2022, 19, 881.

[33] S. Kim, S. Kim, C. Ko, W. Lee, H. D. Kim, Materials Today Bio 2025, 32, 101768.

[34] Y. Ma, J.-Z. Pan, S.-P. Zhao, Q. Lou, Y. Zhu, Q. Fang, Lab Chip 2016, 16, 4658.

[35] L. Guillaume, L. Rigal, J. Fehrenbach, C. Severac, B. Ducommun, V. Lobjois, Sci Rep 2019, 9, 6597.

[36] W. Shi, J. Kwon, Y. Huang, J. Tan, C. G. Uhl, R. He, C. Zhou, Y. Liu, Sci Rep 2018, 8, 6837.

[37] F. Pampaloni, N. Ansari, E. H. K. Stelzer, Cell Tissue Res 2013, 352, 161.

[38] F. M. Robertson, M. A. Ogasawara, Z. Ye, K. Chu, R. Pickei, B. G. Debeb, W. A. Woodward, W. N. Hittelman, M. Cristofanilli, S. H. Barsky, J Biomol Screen 2010, 15, 820.

[39] F. Hirschhaeuser, H. Menne, C. Dittfeld, J. West, W. Mueller-Klieser, L. A. Kunz-Schughart, Journal of Biotechnology 2010, 148, 3.

[40] S. Moreau, R. Flores-Berdines, A. Simon, T. El Jalkh, G. Taret, A. Fomina, C. Dargenet-Becker, A. Estevez-Torres, S. Bernard, H. Salmon, Lab Chip 2025, 25, 6741.

[41] O. M. Kutova, L. M. Sencha, A. D. Pospelov, O. E. Dobrynina, A. A. Brilkina, E. I. Cherkasova, I. V. Balalaeva, Biology (Basel) 2020, 9, 446.

[42] C. Jensen, Y. Teng, Front Mol Biosci 2020, 7, 33.

[43] J. C. Castle, M. Loewer, S. Boegel, J. de Graaf, C. Bender, A. D. Tadmor, V. Boisguerin, T. Bukur, P. Sorn, C. Paret, M. Diken, S. Kreiter, Ö. Türeci, U. Sahin, BMC Genomics 2014, 15, 190.

[44] F. A. Benthani, D. Herrmann, P. N. Tran, L. Pangon, M. C. Lucas, A. H. Allam, N. Currey, S. Al- Sohaily, M. Giry-Laterriere, J. Warusavitarne, P. Timpson, M. R. J. Kohonen-Corish, Oncogene 2018, 37, 663.

[45] P. N. Tay, P. Tan, Y. Lan, C. H.-W. Leung, M. Laban, T. C. Tan, H. Ni, J. Manikandan, S. B. A. Rashid, B. Yan, C. T. Yap, L. H. K. Lim, Y. C. Lim, S. C. Hooi, Int J Oncol 2010, 37, 909.

[46] I. Druzhkova, N. Ignatova, N. Prodanets, N. Kiselev, I. Zhukov, M. Shirmanova, V. Zagainov, E. Zagaynova, Clin Colorectal Cancer 2019, 18, e74.

[47] M. W. Toepke, D. J. Beebe, Lab Chip 2006, 6, 1484.

[48] K. V. Christ, B. B. Smith, F. E. Pfefferkorn, K. T. Turner, n.d.

[49] P. Panuška, J. Smejkal, M. Štofik, Z. Žmudová, K. Španbauerová, J. Havlica, V. Harrandt, S. Vinopal, P. Aubrecht, J. Malý, BioChip J 2024, 18, 393.

[50] S. Kim, P. Y. Lam, A. Jayaraman, A. Han, Biomed Microdevices 2024, 26, 26.

[51] P. Abbyad, R. Dangla, A. Alexandrou, C. N. Baroud, Lab Chip 2011, 11, 813.

[52] D. D. Carlo, Lab Chip 2009, 9, 3038.

[53] J. M. Kelm, N. E. Timmins, C. J. Brown, M. Fussenegger, L. K. Nielsen, Biotech & Bioengineering 2003, 83, 173.

[54] D. Yang, J. Liu, H. Qian, Q. Zhuang, Exp Mol Med 2023, 55, 1322.

[55] N. Boucherit, L. Gorvel, D. Olive, Front. Immunol. 2020, 11, 603640.

[56] X. Jiang, L. Ren, P. Tebon, C. Wang, X. Zhou, M. Qu, J. Zhu, H. Ling, S. Zhang, Y. Xue, Q. Wu, P. Bandaru, J. Lee, H. Kim, S. Ahadian, N. Ashammakhi, M. R. Dokmeci, J. Wu, Z. Gu, W. Sun, A. Khademhosseini, Small 2021, 17, 2004282.

[57] J. M. Ayuso, M. Virumbrales-Muñoz, A. Lacueva, P. M. Lanuza, E. Checa-Chavarria, P. Botella, E. Fernández, M. Doblare, S. J. Allison, R. M. Phillips, J. Pardo, L. J. Fernandez, I. Ochoa, Sci Rep 2016, 6, 36086.

