## Supporting Information for "Micromilled microwells in standard cell culture plates coupled to a thermoplastic microfluidic chip for high-content screening and flow cytometry of colorectal cancer spheroids"

### Supporting informations


**Supporting informations ... 1**

- **Figure SI1. Optical profilometry of the hot-embossed microfluidic channel. ... 2**
- **Figure SI3: Bright-field microscopy images showing the initial ethanol filling process. ... 4**
- **Figure SI4: Liquid renewal within the chip followed by fluorescence. ... 5**
- **Figure SI5: Liquid renewal within the chip followed by fluorescence. ... 6**
- **Figure SI6: Cell seeding within the chip followed by epifluorescence microscopy with nuclear staining. ... 8**
- **Figure SI7: Cell density per microwell of the colorectal cancer cell lines HCT116 and CT26 after cell seeding. ... 9**
- **Figure SI8: Optical profilometry of the micromilled microwell array with a varying depth, showing homogeneous well depths within each row and the possibility of milling up-top** $800\ \mu m$ **without any damage of the substrate. ... 15**
- **Figure SI9: Effect of microwell depth on cell retention and spheroid formation. ... 15**
- **Figure SI10: In-house segmentation algorithm of the nuclear staining for spheroid characterization ... 10**
- **Figure SI11: Automated quality control and spatial mapping of spheroids by the in-house segmentation algorithm based on Hoechst 33342 staining shoewing larger spheroids at turns. ... 11**
- **Figure SI12: Viability of CT26 cells cultured in microwells over 8 days, assessed by flow cytometry for different seeding densities. ... 12**
- **Figure SI13: Orthogonal view of four spheroids stained with SYTOX Green after permeabilisation, and validation of the segmentation masks ... 13**
- **Figure SI14: Cell viability (%) of three human cancer cell lines over time and across repeated microfluidic chip uses. ... 16**
- **Figure SI15: Reproducibility of on-chip β-catenin immunostaining across three independent experiments. ... 14**

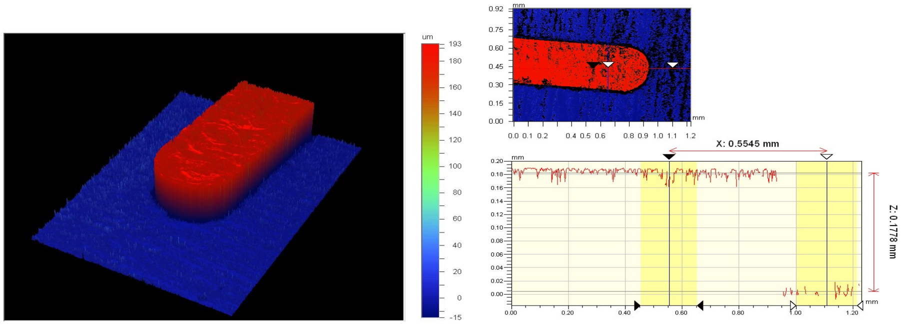


**Figure SI.1. Optical profilometry of the hot-embossed microfluidic channel.**

Surface topography ofa microchannel made in softe thermoplastic polymer obtained by hot embossing, acquired by optical profilometry, to characterize the feature height and the surface roughness. (A) 3D reconstruction and height map of the selected zone. (B) Top-view height map of the same zone, the red lines indicate the position of the profile. (C) Height profile extracted along the horizontal line shown in (B), from which a height difference of 178 µm was measured between the embossed feature and the surrounding surface. This value is lower than the 200 µm imprinted in the mold, corresponding to a replication depth of ≈ 89% (−22 µm). This incomplete replication could appears with hot embossing, where partial polymer filling of the mold cavities and elastic recovery or shrinkage upon cooling and demolding can reduce the final height. Both levels display a fine surface roughness, visible as noise in the 3D view and in the profile. Black areas in (B) and the data gap in (C) correspond to points that could not be measured by the instrument.

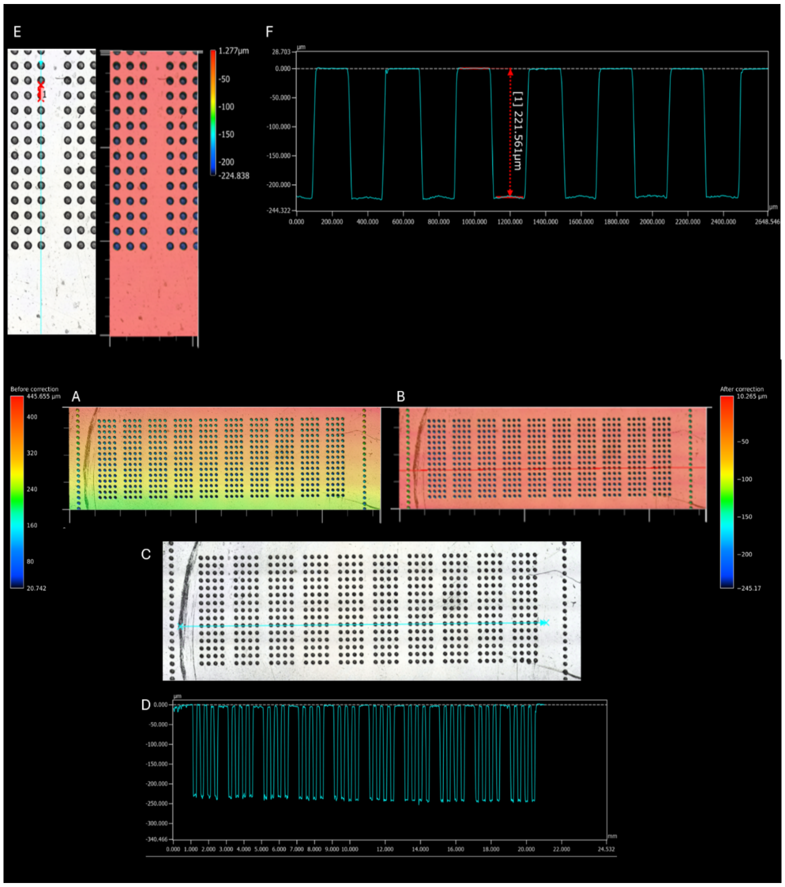


**Figure SI.2. Optical profilometry by white-light interferometry of the micromilled microwell array, showing homogeneous well depths within each column but exceeding the targeted depth.**

Topography of the micromilled microwell plate acquired with a KEYENCE VK-X3000 series 3D. (A–D) Stitched overview of the whole plate (5× objective). (A) 3D height map before plane correction (color scale: +20.7 to +445.7 µm), showing the global tilt of the raw data. (B) 3D height map of the same area after plane correction (color scale: +10.3 to −245.2 µm). (C) Corresponding optical image, with the profile line shown in cyan. (D) Height profile extracted along this line across the plate. The well bottoms lie at a consistent level, around −230 to −250 µm relative to the top surface (0 µm). (E–F) High-resolution view of a column of wells on the left side of the plate (10× objective). (E) Optical image (left) and 3D height map (righ). (F) Height profile extracted along the line indicated in (E), showing flat well bottoms and steep, nearly vertical sidewalls. The depth measured between the top surface and the well bottom is 221.6 µm. It is 21.6 µm (+10.8%) deeper than the targeted 200 µm. Measurements on the middle and right columns gave 227.0 µm and 230.2 µm, respectively (data not shown; mean $226.3 \pm 4.4$ µm, $n = 3$ columns). The wells are therefore highly uniform within a column, but systematically deeper than designed, with a slight increase in depth from left to right (≈ 8.7 µm across the plate). This drift is likely due to the support not being perfectly flat during micromilling and/or to a slight slope of the plate.

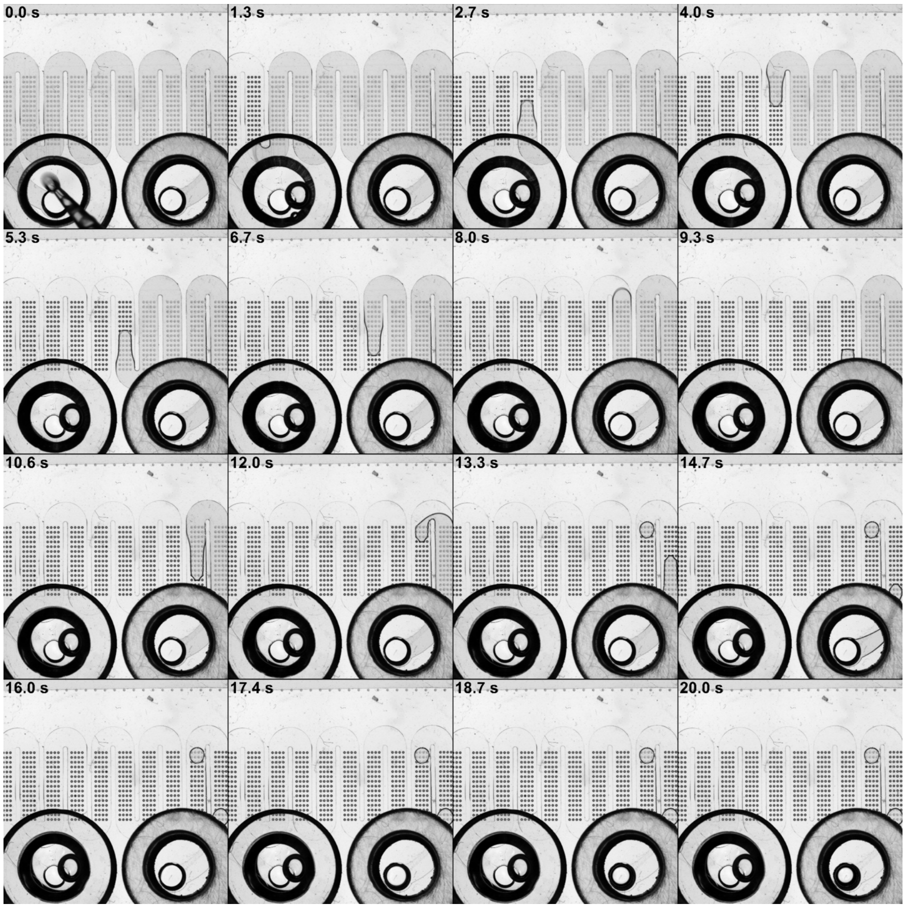


**Figure SI.3: Bright-field microscopy images showing the initial ethanol filling process.**

A volume of 100 µL of 70% ethanol was injected into the left reservoir. The filling process was recorded using a bright-field macroscope to determine the time required to completely fill the chip. The montage shows a representative chip; all chips exhibited a similar filling time of approximately 10 s.

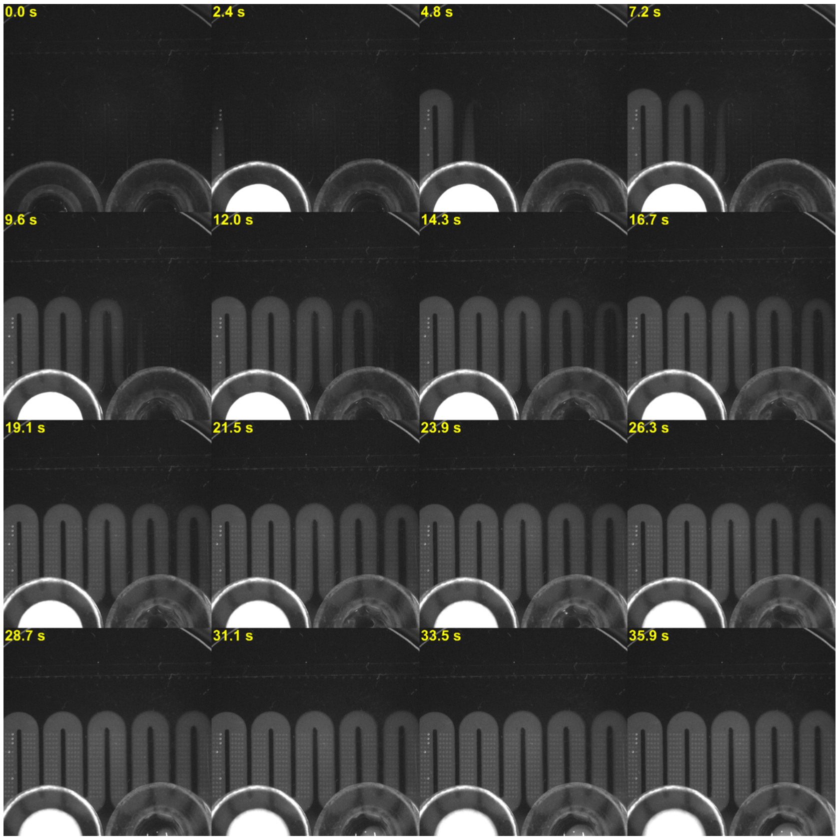


**Figure SI.4: Liquid renewal within the chip followed by fluorescence.**

The time required for medium exchange within the chip by passive pumping was assessed. After filling the chip with ethanol and replacing it with PBS, the chip was emptied and filled with 100 µL of PBS + FITC and the exchange was recorded by fluorescence microscopy. The montage shows a representative chip with fluorescent front progressing along the channel; all chips exhibited a similar filling time of approximately 40 s.

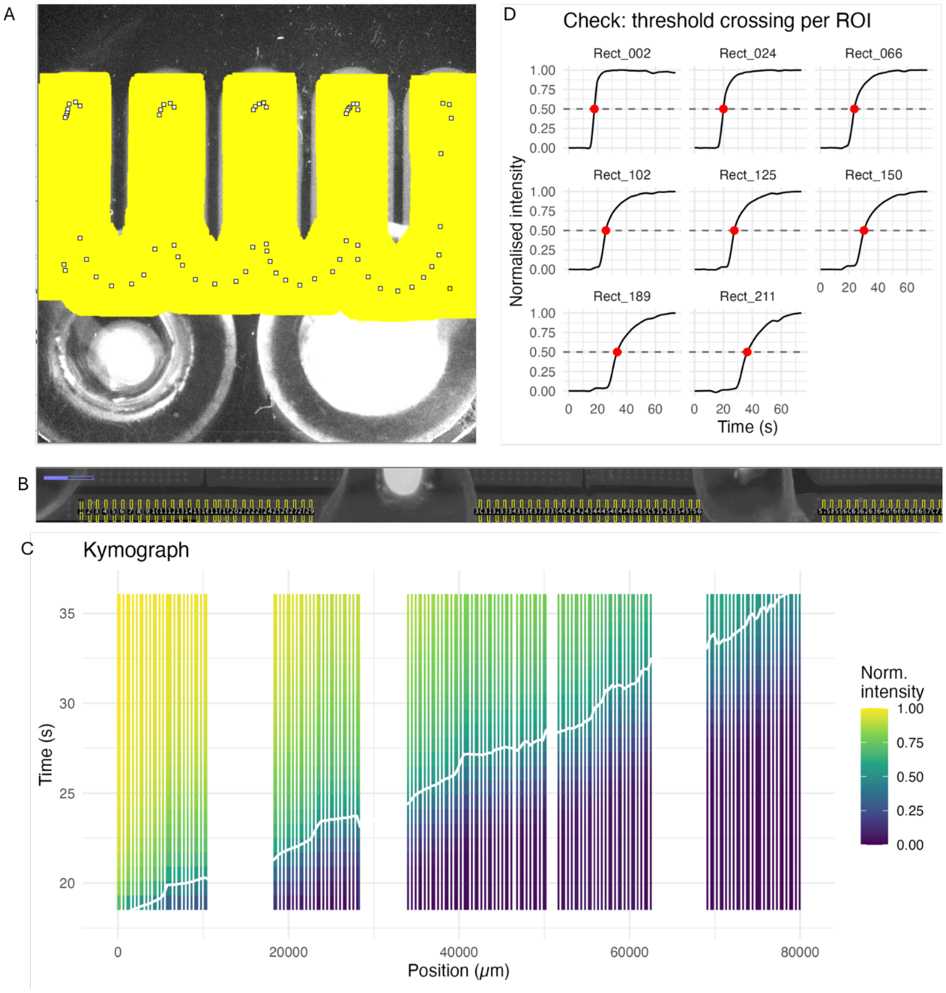


**Figure SI.5: Liquid renewal within the chip followed by fluorescence.**

The time required for medium exchange within the chip by passive pumping was assessed. After filling the chip with ethanol and replacing it with PBS, the chip was filled with PBS + FITC and the exchange was recorded by fluorescence microscopy. Fifteen regions of interest (ROIs) were defined and the fluorescence intensity was extracted at each frame. (A) Channel area straighten within the chip for the analysis. (B) Localisation of the ROIs along the channel, on each turn and in the straight sections. (C) Kymograph position of the front of the fluorophore wave function of time and horizontal position (after straightening the image). (D) Normalized fluorescence intensity as a function of time for each ROI, for five independent chips. The dashed line indicates the half-maximum intensity (0,5), used to define the arrival time of the FITC front at each ROI.

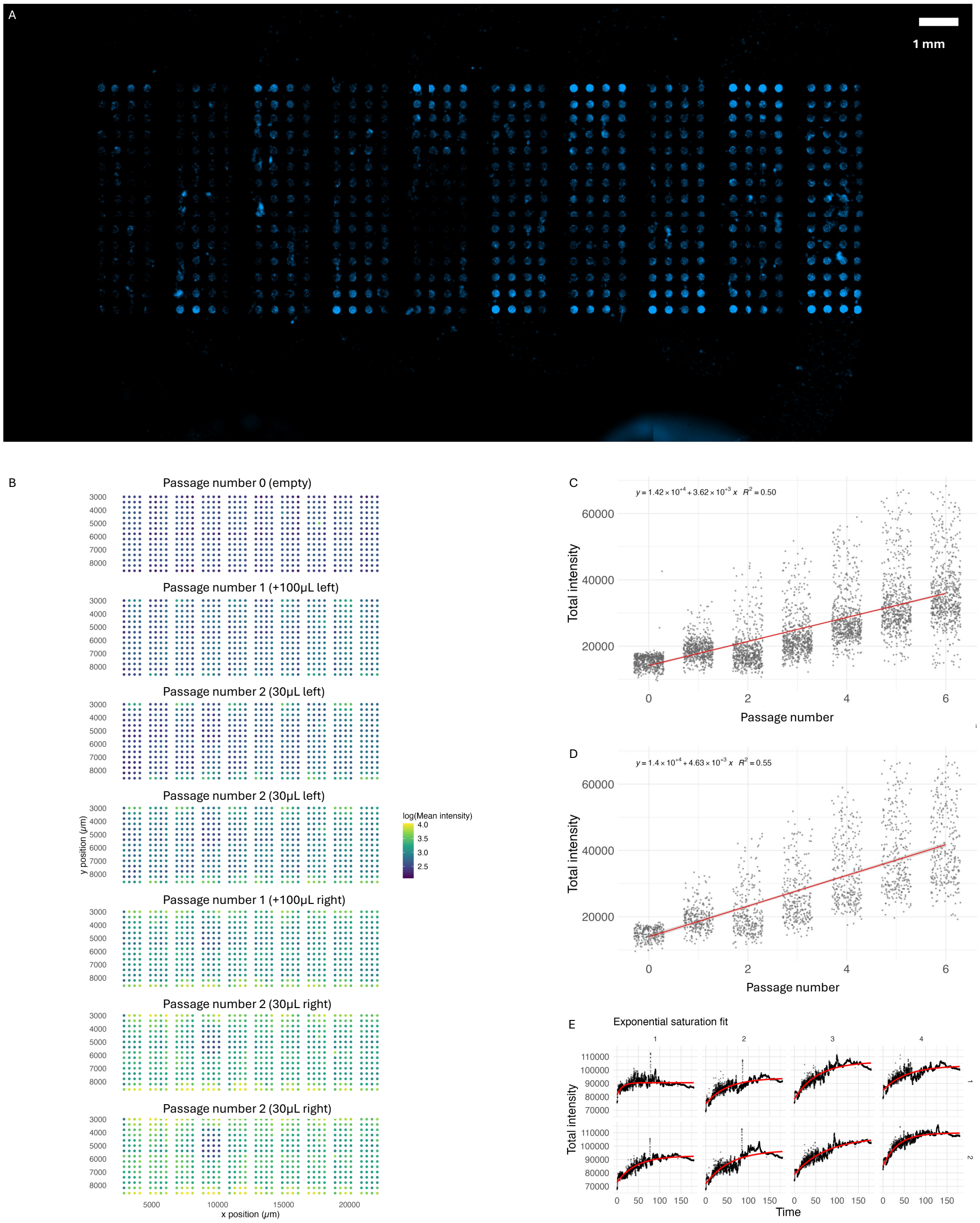

A
1 mm
B
Passage number 0 (empty)
3000 4000 5000 6000 7000 8000
Passage number 1 (+100µL left)
3000 4000 5000 6000 7000 8000
Passage number 2 (30µL left)
3000 4000 5000 6000 7000 8000
Passage number 2 (30µL left)
3000 4000 5000 6000 7000 8000
Passage number 1 (+100µL right)
3000 4000 5000 6000 7000 8000
Passage number 2 (30µL right)
3000 4000 5000 6000 7000 8000
Passage number 2 (30µL right)
3000 4000 5000 6000 7000 8000
5000 10000 15000 20000
x position (µm)
y position (µm)
log(Mean intensity)
4.0 3.5 3.0 2.5
C
$y = 1.42 \times 10^{+4} + 3.62 \times 10^{+3} x$ $R^2 = 0.50$
Total intensity
60000 40000 20000
0 2 4 6
Passage number
D
$y = 1.4 \times 10^{+4} + 4.63 \times 10^{+3} x$ $R^2 = 0.55$
Total intensity
60000 40000 20000
0 2 4 6
Passage number
E
Exponential saturation fit
1 2 3 4
110000 100000 90000 80000 70000
1
110000 100000 90000 80000 70000
2
0 50 100 150
0 50 100 150
0 50 100 150
0 50 100 150
Total intensity
Time

**Figure SI.6: Cell seeding within the chip followed by epifluorescence microscopy with nuclear staining.**

(A) Stitched image acquired after 1 passage of 100 µL of cell suspension from the left side of the chip, before adding the 30µL (twice) and before the reverse-seeding step. More cells are found in the microwells on the right side, as cells progressively sediment along the channel and are therefore more likely to fall into the microwells located downstream. Cell accumulation is also higher in the turns of the channel, which results in bigger spheroids formed in these regions (see Supporting Information S7). To obtain a homogeneous distribution, the seeding direction is reversed during the procedure. Scale bar: 1 mm. (B) Well-by-well maps of fluorescence intensity after each seeding passage. Fluorescence increases progressively in all microwells, with a more pronounced increase at the turns. (C, D) Total intensity versus passage number for (C) the middle microwell and (D) the four microwells before and after each turn. Points: individual microwells; red line: linear regression of the mean intensity across microwells (band: 95% CI). Intensity increases with slice number in both cases, with a larger slope in D (slope $\approx 4.6 \times 10^3$ per slice, $R^2 = 0.55$) than in C (slope $\approx 3.6 \times 10^3$, $R^2 = 0.50$), with increasing inter-microwell dispersion. Both models show linear regression and p-values are $p < 10^{-15}$ . (E) Sedimentation kinetics for each injection. Fluorescence intensity in the microwells rises after each injection and reaches a stable plateau at ~120 s, indicating that cells no longer enter the microwells.

**Commenté [HS1]:** Cleaner les figures: il faut virer les titres et remplacer Slice number par Passage number. Idem pour les cartographies de la B

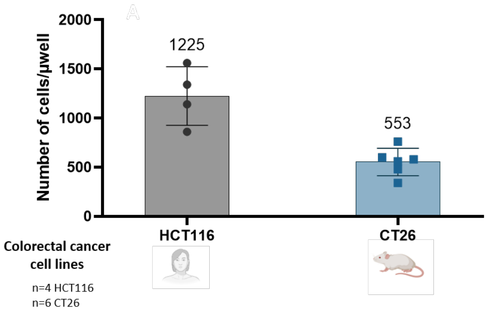


**Figure SI.7: Cell density per microwell of the colorectal cancer cell lines HCT116 and CT26 after cell seeding.**

Average number of cells per microwell for the human cell line HCT116 (gray bar, black circles) and the murine cell line CT26 (blue bar, blue squares). Chips were seeded following the standard protocol (320 µL total of a $4 \times 10^6$ cells/mL suspension), then rinsed until cells remained only in the microwells and the channel was clear. Chips were then opened, 1 mL of medium was added, and cells were counted manually. Cells were assumed to be evenly distributed across the 600 microwells, and the count was divided by 600 to obtain the number of cells per microwell. Bars represent the mean (HCT116: 1225 cells/microwell; CT26: 553 cells/microwell), dots show individual chips, and error bars indicate the standard deviation ($n = 4$ for HCT116; $n = 6$ for CT26). Note that this is an average: cell density is known to be higher in the microwells located immediately before and after the channel turns (the first row of 4 microwells each time), so the distribution is not perfectly uniform.

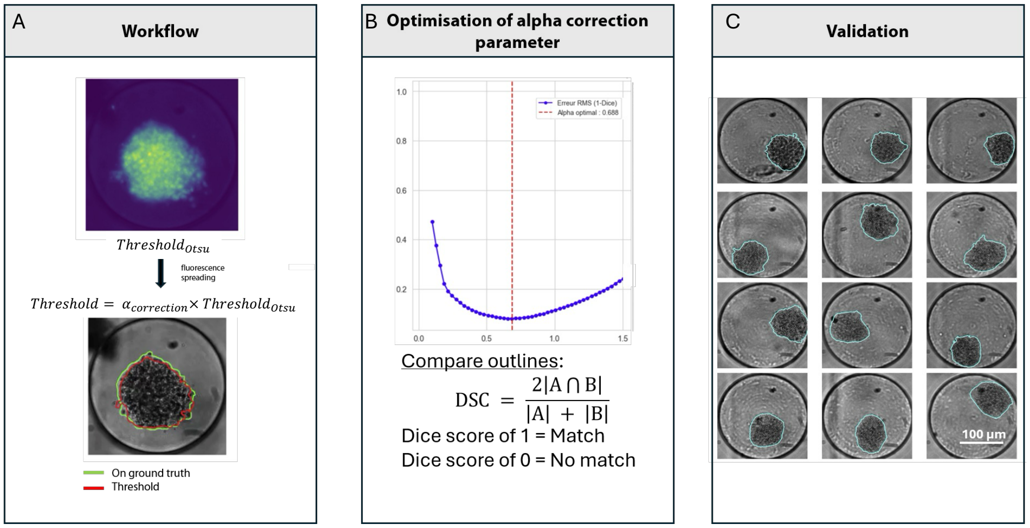


**Figure SI.8: In-house segmentation algorithm of the nuclear staining for spheroid characterization**

**Commenté [JSE2]:** pas de A B C dans la figure

(A) Segmentation workflow. Spheroids were segmented on the Hoechst fluorescence channel using Otsu thresholding. To compensate for fluorescence spreading beyond the spheroid boundary, the Otsu threshold was multiplied by a correction factor $\alpha$ (Threshold = $\alpha$ × Threshold Otsu). The resulting contour (red) is overlaid with the manually annotated ground truth (green) on the brightfield image. (B) Optimization of the correction parameter $\alpha$. Segmentation accuracy was assessed by comparing automated and manual contours using the Dice similarity coefficient ($DSC = 2|A \cap B| / (|A| + |B|)$, where A and B are the automated and manual masks; $DSC = 1$ indicates perfect overlap and 0 no overlap). The root-mean-square error ($1 - DSC$) computed over 200 manually annotated spheroids is plotted as a function of $\alpha$ the optimal value ($\alpha = [0.68]$, red dashed line) was used for all analyses. (C) Representative segmentation contours (cyan) obtained with the optimal $\alpha$, overlaid on brightfield images of spheroids in individual wells (scale bar: 100 µm).

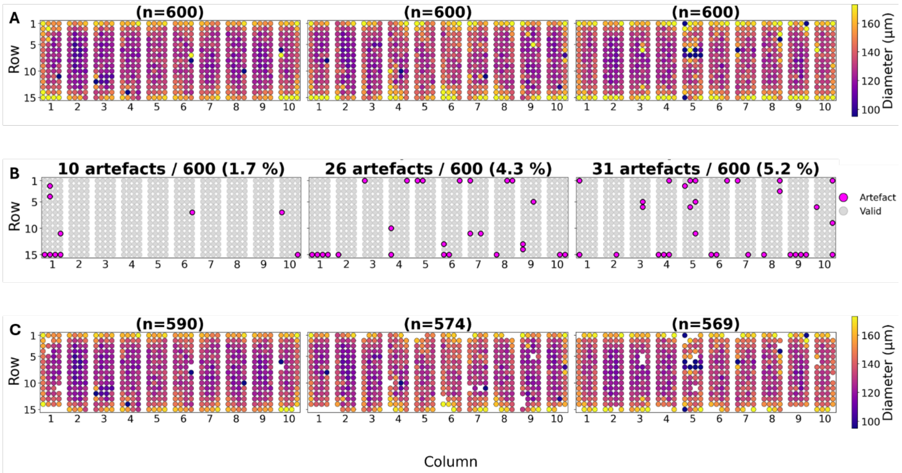


**Figure SI.9: Automated quality control and spatial mapping of spheroids by the in-house segmentation algorithm based on Hoechst 33342 staining shoewing larger spheroids at turns.**

Well-by-well maps of spheroid diameter for HCT116 spheroids at day 9. (A) Diameter of all segmented spheroids (n = 600 wells per chip). (B) Location of the spheroids automatically flagged as artefacts by the algorithm (magenta) efined as objects with an equivalent diameter ≥ 200 µm or a maximum Feret diameter > 190 µm representing 1.7 %, 4.3 % and 5.2 % of the wells, respectively. (C) Diameter maps after artefact exclusion (n = 590, 574 and 569 spheroids). Mapping each measurement back to its well position allows flagged objects to be visually checked and excluded, and reveals spatial patterns across the chip, such as larger spheroids in turns.

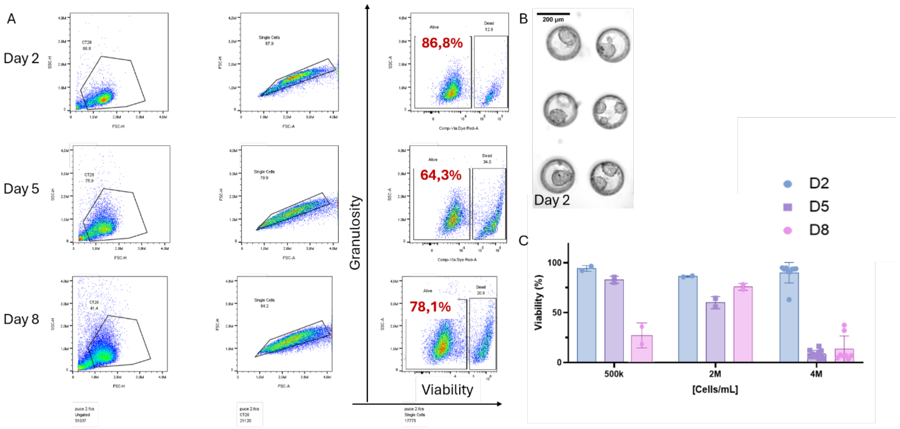


**Figure SI.10: Viability of CT26 cells cultured in microwells over 8 days, assessed by flow cytometry for different seeding densities.**

CT26 cells were seeded in microwells at three densities (500k, 2M and 4M cells/mL) and analyzed by flow cytometry after 2, 5 and 8 days of culture (D2, D5, D8). (A) Gating strategy for a representative sample [2M cells/mL] at D2 (top), D5 (middle) and D8 (bottom). First column: cells were gated on FSC-H vs SSC-H to exclude debris (CT26 gate 96.8%, 75.9% and 41.4% of events at D2, D5 and D8, respectively). Second column: single cells were selected on FSC-A vs FSC-H (87.9%, 79.9% and 84.2%) to exclude doublets. Third column: viability was assessed using Via-Dye Red from Cytek, plotted against side scatter (SSC-A, granularity). Live (dye-negative) and dead (dye-positive) populations were gated, giving 86.8%, 64.3% and 78.1% live cells at D2, D5 and D8, respectively. (B) Representative brightfield image of the microwells at D2 for the 2Millions/mL concentration, showing cell aggregates formed in each well. Scale bar: 200 µm. (C) Cell viability (%) at D2, D5 and D8 for each seeding density. Bars show mean ± SD and dots show individual measurements (n = 2-7 per condition biological replicates). Viability was high at D2 for all densities (≈ 87–95%), but decreased over time at 500k (≈ 27% at D8) and at 4M (≈ 10–14% at D5 and D8), whereas the 2M condition remained at ≈ 60–76%. The drop in viability for 500k is probably due to cytometry error because instruments breakdown

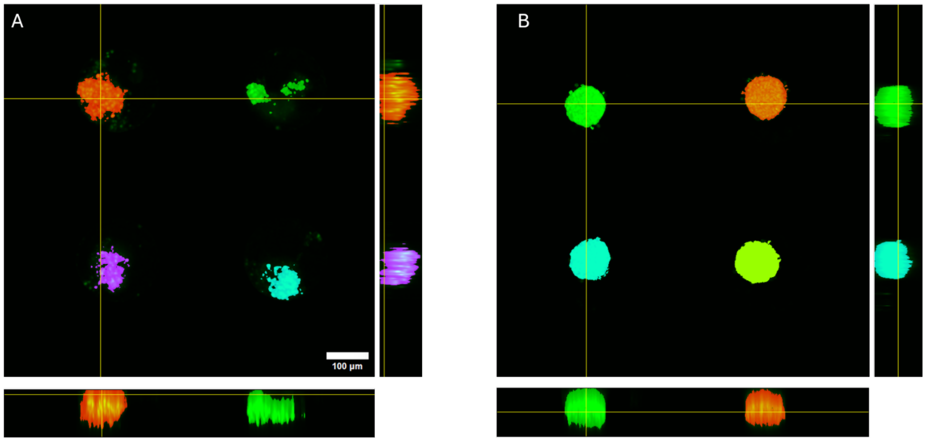


**Figure SI.11: Orthogonal view of four spheroids stained with SYTOX Green after permeabilisation, and validation of the segmentation masks**

Masks generated with the MorphoLibJ plugin in ImageJ were overlaid on the raw fluorescence images, showing good agreement between the segmented regions and the actual spheroids. The yellow lines indicate the positions of the orthogonal planes (XY, XZ and YZ). (A) CT26 spheroids. (B) HCT116 spheroids. Scale bar: 100 µm

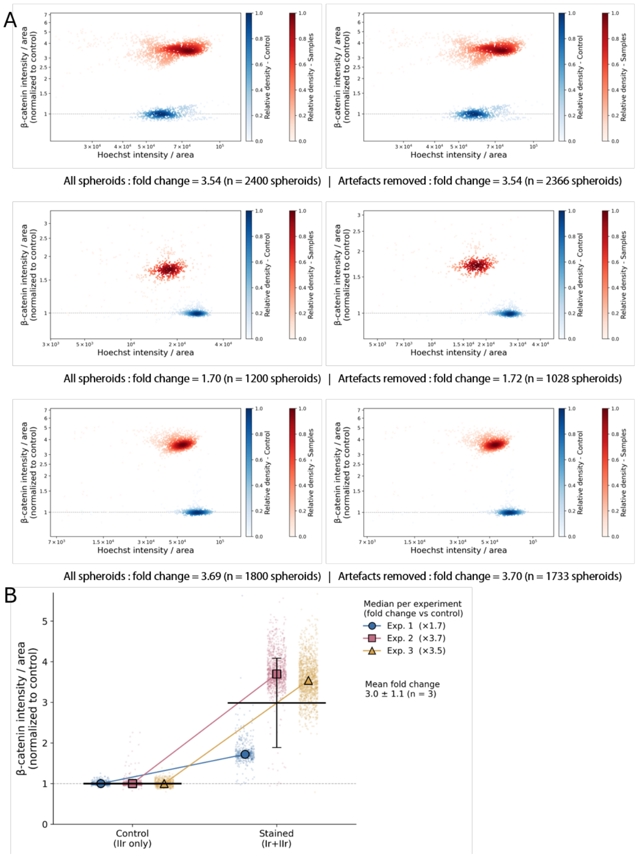


**Figure SI.12: Reproducibility of on-chip β-catenin immunostaining across three independent experiments.**

Cytometry-like density plots of β-catenin intensity versus Hoechst intensity for each independent experiment (one row per experiment), including all segmented spheroids (left) or after automated exclusion of artefacts (right). Both intensities were normalized to spheroid area, and β-catenin was further normalized to the median of the secondary-only control of the same experiment (log scale). Stained spheroids (Ir+IIr) are shown in red and control spheroids (IIr only) in blue; color scales indicate the relative density of spheroids within each group. The median fold change and the number of spheroids analyzed are indicated below each pair of plots. Excluding artefacts (diameter ≥ 200 µm or a maximum Feret diameter > 190 µm) had a negligible effect on the fold change (≤ 0.02), showing that the quantification is robust to segmentation artefacts. (B) SuperPlot[1] of β-catenin intensity in control and stained spheroids from the three experiments after artefact exclusion. Small dots represent individual spheroids, colored by experiment; large symbols represent the median of each experiment, connected between conditions. Black lines and error bars indicate the mean ± SD of the experiment medians (n = 3). Experiment 1 was imaged 3 days after secondary antibody incubation, whereas experiments 2 and 3 were imaged on the same day.

A

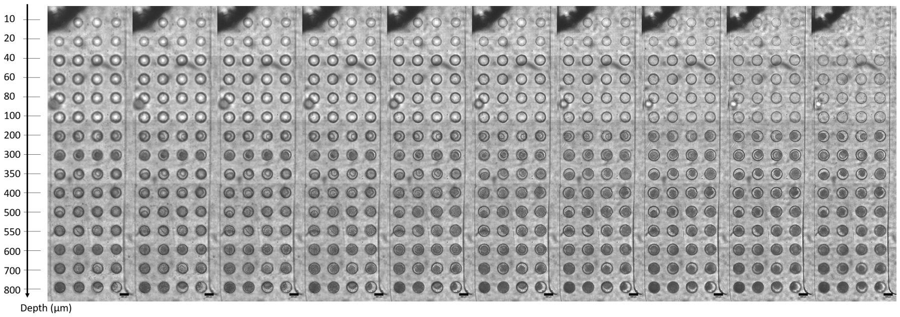


B

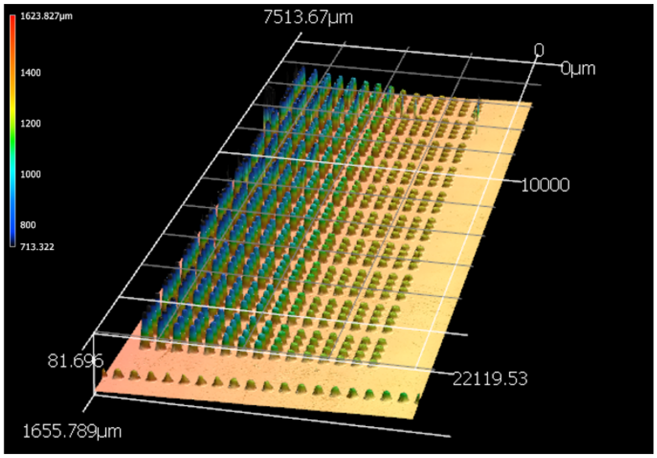


**Figure SI.13: Effect of microwell depth on cell retention and spheroid formation.**

(A)Brightfield z-stack of one column of a depth-gradient chip seeded with HCT116 cells, after 2 days of culture. Each row corresponds to microwells of a given depth, from $10\ \mu m$ (top) to $800\ \mu m$ (bottom; 15 depths), and the 10 images show successive focal planes of the same column. No cell sedimentation was observed in the 10 µm-deep microwells. In microwells from $20$ to $100\ \mu m$ deep, cells partially sedimented but were progressively washed out by successive rinses. Compact spheroids formed in microwells between $200$ and $400\ \mu m$ deep. Beyond $400\ \mu m$, the spheroids were not clearly aggregated, probably due to a too important initial number of cells. The Dean flow effect can be observed on the last row. Scale bar: $200\ \mu m$. (B) Optical profilometry of the micromilled microwell array with a varying depth, showing homogeneous well depths within each row and the possibility of milling up-top $\boldsymbol{800\ \mu m}$ without any damage of the substrate.

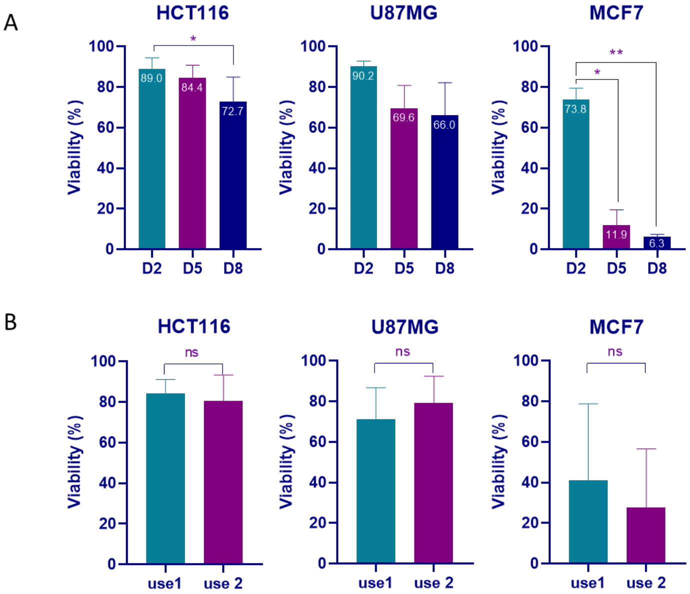


**Figure SI.13: Cell viability (%) of three human cancer cell lines over time and across repeated microfluidic chip uses.**

(A)Viability of HCT116 (colorectal carcinoma), U87MG (glioblastoma), and MCF7 (breast adenocarcinoma) cells measured on day 2 (D2), day 5 (D5), and day 8 (D8). Data are presented as mean ± SEM. Statistical analysis was performed using a Kruskal–Wallis test followed by Dunn's multiple comparisons test (*$p < 0.05$, **$p < 0.01$). **(B)** Cell viability after the first (use 1) and second (use 2) use of the microfluidic chip for each cell line. Data are presented as mean ± SEM and were compared using a Mann–Whitney U test (ns: not significant).
